# Beyond Identification Counts: Benchmarking Missingness, Quantitative Reliability, and Biological Inference Across Four DIA Proteomics Pipelines

**DOI:** 10.64898/2026.12.01.770178

**Authors:** Uladzislau Vadadokhau, Peyman Choopanian, Faezeh Ramezani, Aleksandra Shabanova, Sushmita Mago, Andrea Cerullo, Guoqing Cheng, Aleksandra Poluianova, Ida Hilska, Huai Hui Wong, Shabnaz Koochakkhani, Nika Mikhailava, Jannika Mansikkaviita, Iiris Terävä, Muskan Kumari, Yingjia Chen, Rhiannon Newman, Niina Aho, Olli Carpen, Rabah Soliymani, Sami T. Tuomivaara, Tom D. Müller, Sam Wein, Mathias Wilhelm, Roman Zubarev, Markku Varjosalo, Mohieddin Jafari

## Abstract

Data-independent acquisition mass spectrometry enables comprehensive quantitative proteomics, but computational algorithmic diversity inevitably leads to varying peptide and protein identification coverage, missing-value characteristics, and quantitative reliability. Evaluating software performance using identification counts alone therefore provides an incomplete assessment of their performance. Four proteomics analysis pipelines, namely AlphaDIA, DIA-NN, MaxDIA, and Spectronaut, were compared using a high-grade serous ovarian carcinoma dataset investigating the effects of c-Jun knockout and their responses to cisplatin and JNK-IN-8, an irreversible pan-JNK inhibitor. Identification coverage and missingness were evaluated across technically accepted mass spectrometry runs, while quantitative precision and downstream biological inference were assessed using a curated subset of 68 runs. Performance was evaluated through identification overlap, complete-submatrix analysis, missingness, nestedness, abundance-dependent variability, fold-change agreement, differential abundance testing, and genotype-by-treatment interaction analyses. JUN quantification was additionally examined as a targeted measure of the intended biological perturbation. The pipelines differed substantially in identification yield, missing-value patterns, and quantitative precision. MaxDIA reported the largest initial precursor feature set, whereas Spectronaut exhibited the highest observed-entry fractions and strongly nested precursor-level missingness. Complete-submatrix analysis revealed differences in the trade-off between retaining features and samples. Despite its comparatively high completeness, Spectronaut exhibited a multimodal precursor-intensity distribution, including a pronounced low-intensity population, and elevated residual variability among low-abundance proteins. AlphaDIA and DIA-NN generally exhibited lower quantitative variability and frequently identified larger sets of significantly differentially abundant protein groups. Fold-change estimates showed broadly consistent directions but differed in magnitude. Among the 7,460 protein groups testable across all four pipelines, only 16 were significant for the joint genotype-by-treatment interaction in every pipeline. Targeted JUN analysis revealed reduced protein abundance in knockout samples across all four pipelines, although estimated effect sizes and genotype discrimination differed. DIA-NN achieved the highest JUN-based genotype-discrimination area under the receiver operating characteristic curve (AUC = 0.937), followed by AlphaDIA (0.871), Spectronaut (0.859), and MaxDIA (0.790). No single pipeline consistently outperformed the others across all benchmarking criteria, demonstrating that greater identification yield does not necessarily translate into more complete quantitative data and that greater completeness does not consistently correspond to higher measurement precision. Nevertheless, DIA-NN emerged as the preferred pipeline for the biological objectives of this study, supported by its relatively low quantitative variability, consistent detection of JUN depletion, and highest observed within-dataset genotype discrimination. These results emphasize the importance of selecting proteomics analysis software according to study-specific objectives while considering identification coverage, missing-value structure, and quantitative reliability.

## 1. Introduction

Mass spectrometry-based proteomics is an essential approach for the comprehensive and quantitative characterization of proteins in biological systems, providing insights into cellular responses and molecular mechanisms associated with health and disease^1,2^. Concurrent advances in sample preparation, liquid chromatography (LC), tandem mass spectrometry (MS/MS), and data analysis have substantially increased the depth and throughput of proteome measurements. In particular, data-independent acquisition (DIA) has emerged as a powerful strategy for large-scale quantitative proteomics because it enables deep, systematic, and re-minable datasets. Compared to conventional data-dependent acquisition approaches (DDA), DIA offers the potential for improved quantitative consistency, broader proteome coverage, and perhaps most strikingly, fewer stochastic identification events across large sample collections^3^.

Despite these advantages, DIA data analysis remains computationally challenging^4^. The simultaneous fragmentation of multiple peptide precursors generates complex spectra containing overlapping fragment-ion signals, requiring sophisticated algorithms for peptide identification, interference correction, signal extraction, and protein quantification^4^. A variety of computational tools have been developed to address these challenges, differing in their underlying algorithms, spectral-library strategies, scoring strategies, as well as identification filtering, and quantitative signal processing. Consequently, the same raw DIA-MS data may produce different precursor and protein identification lists, quantitative intensity matrices, and downstream biological conclusions depending on the software used for analysis.

AlphaDIA^5^, DIA-NN^6^, MaxDIA^7^, and Spectronaut^8^ represent different computational approaches to extracting identification and quantitative information from DIA measurements. DIA-NN uses neural-network-based approaches for peptide identification and interference-aware quantification, while Spectronaut provides an integrated environment for DIA data processing and quantitative analysis. AlphaDIA and MaxDIA offer additional algorithmic strategies for analyzing complex DIA datasets. Although these tools aim to extract reliable quantitative information from the same underlying measurements, differences in their processing procedures may influence both the number of reported identifications and the quality and completeness of the resulting quantitative data.

A central challenge in comparative proteomics is the occurrence of missing quantitative values^9,10^. Missingness is commonly attributed to limitations of mass spectrometric detection, including low peptide abundance, ion interference, insufficient signal-to-noise ratios, and run-to-run variation in chromatographic peak detection and peptide identification^10–14^. However, missing values in the final quantitative matrix do not arise exclusively from the acquisition process. In DIA proteomics, raw mass spectrometric signals undergo multiple computational processing steps, including spectral matching, precursor identification, false discovery rate (FDR) control, chromatographic peak detection and integration, interference correction, quantification, and protein-level summarization. Decisions made at these stages determine not only which peptides and proteins are identified but also which quantitative measurements are accepted, filtered, or reported. Consequently, a peptide signal may be present in the acquired data but remain unreported because it fails software-specific confidence thresholds, does not satisfy quantification criteria, or is removed during subsequent processing. Differences in scoring algorithms, signal extraction strategies, filtering rules, and missing-value handling may therefore produce distinct patterns of missingness even when computational pipelines analyze identical raw measurements. Importantly, the absence of a reported quantitative value does not necessarily indicate the biological absence of the corresponding peptide or protein, nor does it always imply that the mass spectrometer failed to acquire a corresponding signal. These distinctions are consequential because missing-value patterns influence the number of features retained for statistical analysis, the comparability of measurements across samples and experimental conditions, and the reliability of downstream biological inference^9,15^. Understanding how different DIA analysis pipelines generate and organize missing values is therefore essential for distinguishing limitations of the underlying measurements from software-dependent characteristics of the reported quantitative data.

The performance of a DIA analysis pipeline should therefore not be evaluated solely by the total number of identified precursors or protein groups. The amount and organization of missing values are equally important, because two pipelines reporting similar numbers of proteins may produce quantitative matrices with markedly different completeness and usability. Moreover, the overall percentage of missing values does not fully describe the structure of missingness^16^. Missing entries may be concentrated in particular samples, proteins, or abundance ranges, or they may be distributed more broadly across the matrix. These patterns determine how much quantitative information can be retained without imputation or exclusion of samples and features. Methods for characterizing missing-data structure provide an opportunity to move beyond simple completeness percentages. For example, the identification of maximal complete submatrices allows the trade-off between retained proteins or precursors and retained samples to be examined explicitly^17,18^. Similarly, nestedness-based analyses can describe whether missing entries follow an ordered structure or are distributed in a less predictable manner^19,20^. Such approaches are particularly relevant to proteomics because precursor-level missingness can differ substantially from protein-level missingness after peptide-to-protein aggregation. A comprehensive comparison of DIA software should therefore consider missing-value amount and structure at both levels.

A second major consideration is the quality of the quantitative values associated with reported identifications. Greater identification depth does not necessarily translate into greater quantitative precision. Measurements may differ in their variability across biological and technical replicates, their dependence on signal abundance, and their sensitivity to sample preparation or acquisition effects. Furthermore, software-dependent differences in quantitative intensities may propagate into estimated protein abundance changes, standard errors, statistical significance, and the reproducibility of biological findings. Thus, an analysis pipeline that reports more quantified proteins or fewer missing values may not necessarily provide more reliable measurements for downstream hypothesis testing. Assessing quantitative performance requires examining several complementary characteristics. Sample-level relationships can reveal systematic variation associated with biological conditions or experimental batches. Abundance-dependent residual variation provides information about quantitative precision across the measured proteome. Agreement in estimated protein fold changes indicates whether pipelines recover similar biological effects from the same measurements, while comparisons of differential abundance results show how computational differences affect statistical conclusions. Importantly, the number of statistically significant proteins should not be interpreted as a direct measure of analytical accuracy in the absence of an independent ground truth^21^. Rather, statistical detection must be considered together with quantitative variability, effect-size agreement, and the set of proteins available for testing.

Biologically complex experimental datasets provide a relevant setting for evaluating DIA analysis pipelines because they capture variation in protein abundance, biological perturbations, and treatment responses. High-grade serous carcinoma (HGSC) is characterized by frequent recurrence and resistance to platinum-based chemotherapy, highlighting the need to understand the molecular determinants of treatment response^22,23^. The transcription factor c-Jun, a component of the activator protein-1 (AP-1) regulatory network, has been implicated in cellular stress signaling and chemotherapy response^24,25^. Previous work by the collaborating research group identified c-Jun as a potential regulator of platinum sensitivity in HGSC, with elevated expression associated with poorer clinical outcomes and experimental c-Jun knockout associated with increased chemotherapy sensitivity^26^. These observations motivated a DIA proteomics investigation of c-Jun knockout and responses to cisplatin and the JNK inhibitor JNK-IN-8. The resulting dataset, comprising knockout and control samples under different treatment conditions, provides biologically relevant contrasts for evaluating quantitative precision, differential abundance, and genotype-by-treatment interactions across DIA pipelines. As the direct target of the genetic perturbation, JUN also provides a targeted endpoint for comparing genotype-associated abundance changes, statistical uncertainty, and discrimination between knockout and control samples. This combination of proteome-wide and targeted analyses enables assessment of how software-dependent quantitative differences influence the interpretation of a specific biological question.

In this study, we systematically compared four DIA proteomics analysis pipelines: AlphaDIA, DIA-NN, MaxDIA, and Spectronaut (**Figure 1**). Our evaluation focused on two complementary aspects of analytical performance. First, we investigated the completeness and structure of precursor- and protein-level quantitative data. This included the identification of maximal complete submatrices and the assessment of missing-value nestedness. Second, we evaluated identification coverage and quantitative reliability through comparisons of protein abundance variability, fold-change estimates, and downstream statistical results. Differential abundance and genotype-by-treatment interaction analyses were used to examine how software-dependent differences influence biological inference. We also assessed JUN protein quantification as a targeted measure of the intended genetic perturbation. This analysis allowed us to compare the ability of each pipeline to detect genotype-associated abundance changes and distinguish knockout from control samples. By applying a common evaluation framework to the same experimental dataset, we aimed to characterize the trade-offs between identification coverage, data completeness, and quantitative reliability. The objective of the current study was not to identify a universally superior pipeline but to examine how analytical performance and study-specific priorities can be used to inform the selection of DIA proteomics software.

**Figure 1.**
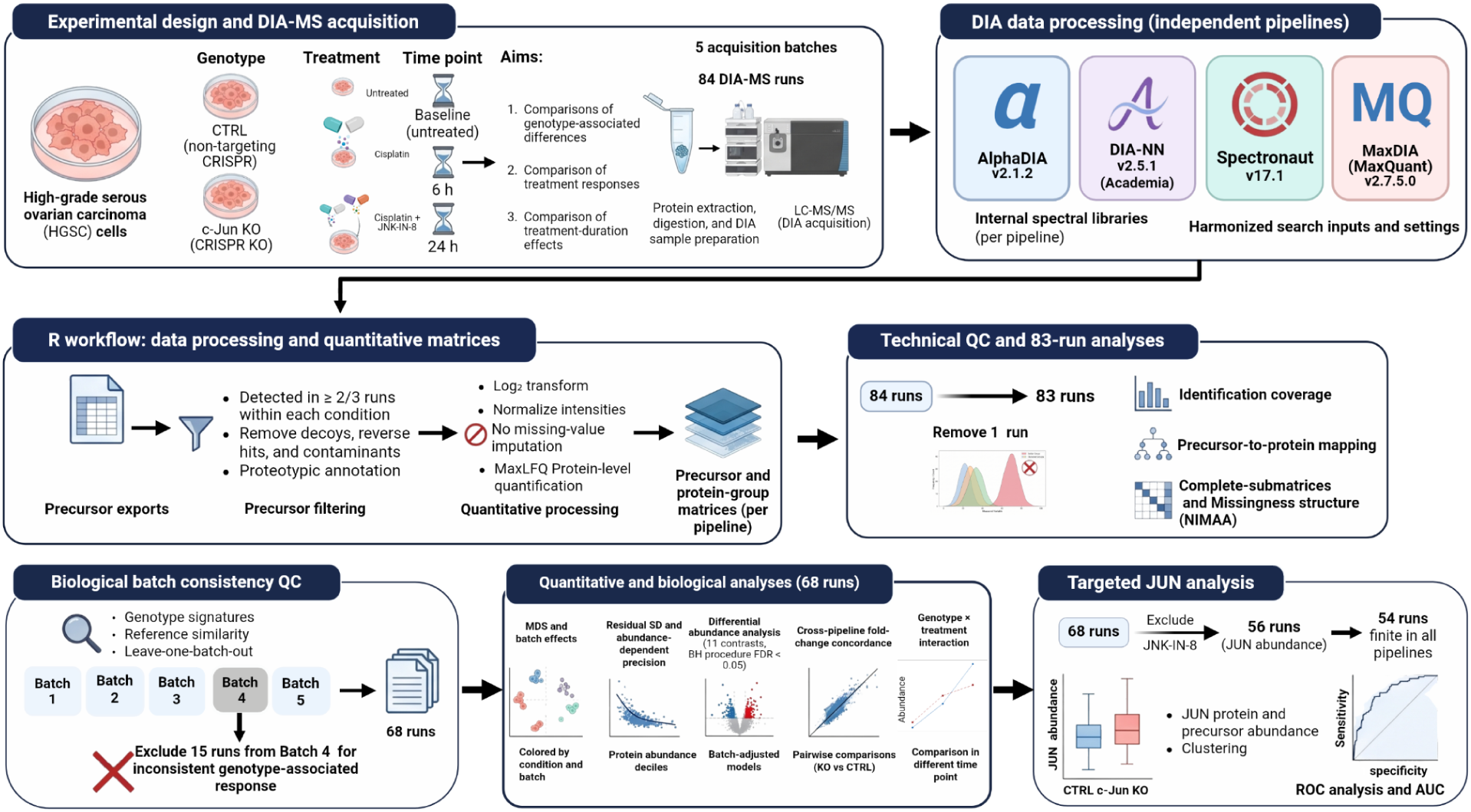
Overview of the experimental and computational workflow for DIA proteomics benchmarking. HGSC control and c-Jun knockout cells were analyzed under different treatment conditions, generating 84 DIA-MS runs across five batches. Raw data were independently processed using AlphaDIA, DIA-NN, MaxDIA, and Spectronaut, followed by standardized precursor filtering and quantitative processing without missing-value imputation.

## 3. Results

### 3.1. DIA analysis pipelines differ in identification yield and precursor-to-protein coverage

To evaluate the influence of computational processing on identification yield, a common DIA-MS dataset derived from the HGSC experiment was analyzed independently using AlphaDIA, DIA-NN, MaxDIA, and Spectronaut. The initial dataset comprised 84 LC-MS runs acquired across five preparation and acquisition batches. One run (`Group1_c-jun_KO_1`) was excluded following sample-level quality control because of an atypical precursor-intensity distribution observed across multiple pipelines (**Figure 2**). The remaining 83 technically accepted runs were retained for comparisons of identification coverage and missing-value characteristics. The distribution of retained LC-MS runs across genotype, treatment, time point, and acquisition batch is summarized in Supplementary Figure S1.

**Figure 2.**
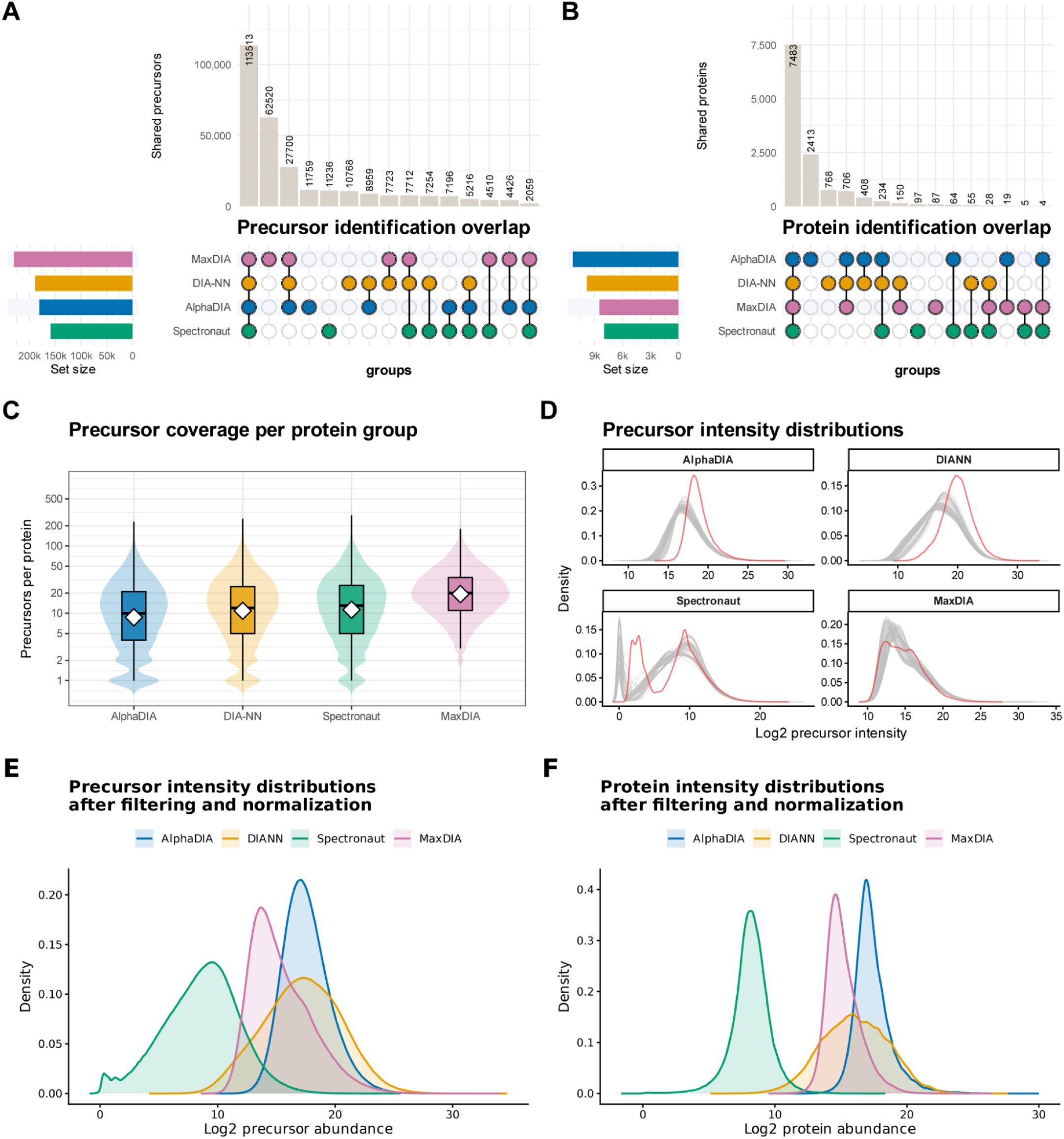
Precursor coverage and identification overlap across four DIA proteomics analysis pipelines. (A) UpSet plot showing shared and pipeline-specific precursor identifications across AlphaDIA, DIA-NN, MaxDIA, and Spectronaut. Precursors were harmonized using stripped peptide sequences and charge states, with modified peptide forms sharing the same sequence and charge collapsed into a single identifier. Vertical intersection bars indicate the number of precursor identifiers shared by each pipeline combination, while horizontal set-size bars represent the total number reported by each pipeline. (**B**) UpSet plot showing shared and pipeline-specific protein-group identifications based on exact matching of reported protein-group identifiers. Vertical bars indicate intersection sizes, and horizontal bars represent the total number of protein groups reported by each pipeline. In both UpSet plots, filled dots and connecting lines indicate the pipelines contributing to each intersection. (C) Violin plots with embedded boxplots; white diamonds indicate the mean, comparing the number of unique peptide sequence–charge combinations per protein group across AlphaDIA, DIA-NN, MaxDIA, and Spectronaut. Boxes represent the interquartile range, horizontal lines indicate the median, and whiskers extend to 1.5 times the interquartile range. Precursor counts are displayed on a logarithmic (log10) scale. **(D)** Run-level kernel density distributions of log2 precursor intensities before precursor filtering and normalization, displayed separately for each pipeline. Gray curves represent individual LC-MS runs, while red curves highlight the run identified as a QC outlier. Spectronaut exhibits a distinct low-intensity population, including a sharp peak near log2 intensity zero corresponding to reported intensity values of one. **(E)** Pooled kernel density distributions of normalized log2 precursor abundances following precursor filtering and normalization. All finite precursor intensities across the 83 retained LC-MS runs were pooled separately for each pipeline. **(F)** Pooled kernel density distributions of log2 protein-group abundances following precursor filtering, normalization, and protein-level aggregation using MaxLFQ. All finite protein-group abundances across the 83 retained runs were pooled separately for each pipeline.

The pipelines differed substantially in precursor reporting and in the number of precursors assigned to individual protein groups (**Figure 2A-B**). In the initial 84-run quantitative exports, MaxDIA reported 361,717 precursor features, followed by AlphaDIA with 324,817, DIA-NN with 305,009, and Spectronaut with 201,310. MaxDIA also exhibited the highest median number of precursors per protein group, followed by Spectronaut, DIA-NN, and AlphaDIA. These differences indicate substantial software dependence in precursor reporting, although a larger number of reported features does not necessarily imply greater quantitative completeness or accuracy. Cross-pipeline comparisons revealed substantial identification overlap. After harmonizing precursor identifiers using stripped peptide sequences and charge states, 113,513 precursor identifiers were shared across all four pipelines (**Figure 2C**). At the protein-group level, 7,483 identifiers were common to all four outputs. Additional identifications were reported by individual pipelines or subsets of pipelines, demonstrating that the software tools did not produce identical identification sets from the same raw measurements.

To further characterize software-dependent quantitative reporting, precursor-level intensity distributions were examined before and after filtering and normalization (**Figure 2D–F, Supplementary Figure S4**). Before processing, AlphaDIA, DIA-NN, and MaxDIA exhibited broadly unimodal intensity distributions with distinct central locations. In contrast, Spectronaut exhibited a pronounced low-intensity population and a sharp peak at a log2 intensity of zero, corresponding to an original intensity value of one and accounting for 6.52% (1,102,872) of its reported precursor intensity values (**Figure 2D**). Among target-labeled intensity-one observations, identification confidence was predominantly low (median posterior error probability [PEP] = 0.725; median C-score = −31.37), with 93.5% exhibiting PEP values greater than 0.1. Consequently, for Spectronaut, reported precursor intensity values equal to one were converted to missing values (NA) before precursor filtering and normalization. Precursors were subsequently retained if detected in at least two-thirds of the runs within at least one experimental condition. Although the sharp peak was substantially reduced following these processing steps, the broader low-intensity population persisted (**Figure 2E**), indicating that the distinctive Spectronaut intensity distribution was not attributable solely to measurements with an original intensity value of one. The effects of filtering and normalization on between-run median intensity alignment are shown in **Supplementary Figure S4**.

Differences in intensity distributions remained evident following protein-level aggregation using MaxLFQ (**Figure 2F**). Spectronaut exhibited a protein-intensity distribution centered at substantially lower reported log2 intensities than the other pipelines, while AlphaDIA, DIA-NN, and MaxDIA also differed in their distributional locations and shapes. These differences may reflect software-specific intensity scales, quantitation procedures, and reporting conventions rather than differences in underlying biological protein abundance or quantitative accuracy.

These findings show that DIA analysis pipelines differ in identification coverage and precursor-to-protein representation despite being applied to the same raw measurements under harmonized analysis settings. All pipelines received identical input .raw files and equivalent search parameters, including the same FASTA databases containing target and contaminant protein sequences, enzyme specificity, and the permitted number of missed cleavages. The principal exception was spectral library generation, which was performed internally by each pipeline using its respective algorithms. Consequently, the observed differences reflect the combined effects of software-specific spectral library generation, identification, protein grouping, and reporting procedures rather than differences in the supplied sequence databases or intended search settings.

### 3.2. Quantitative matrices differ in missing-value burden, completeness, and structure

The usability of quantitative proteomics data depends not only on the number of reported features but also on the availability of their measurements across samples. No missing-value imputation was applied, preserving missing entries in the reported quantitative matrices during downstream processing. To characterize this aspect of pipeline performance, we evaluated missing-value patterns at precursor and protein-group levels using complete-submatrix analysis and nestedness-based measures. We first applied NIMAA to identify large complete submatrices and examine the trade-off between retaining quantitative features and retaining LC-MS runs (**Figure 3**). At the protein-group level, AlphaDIA yielded a complete submatrix comprising 8,937 protein groups across 82 of the 83 retained runs. DIA-NN, Spectronaut, and MaxDIA produced complete submatrices containing 7,557, 7,581, and 7,515 protein groups, respectively, each spanning all 83 runs. AlphaDIA therefore retained the largest number of protein groups in its selected complete submatrix, whereas the other pipelines retained all samples with somewhat fewer protein groups.

**Figure 3.**
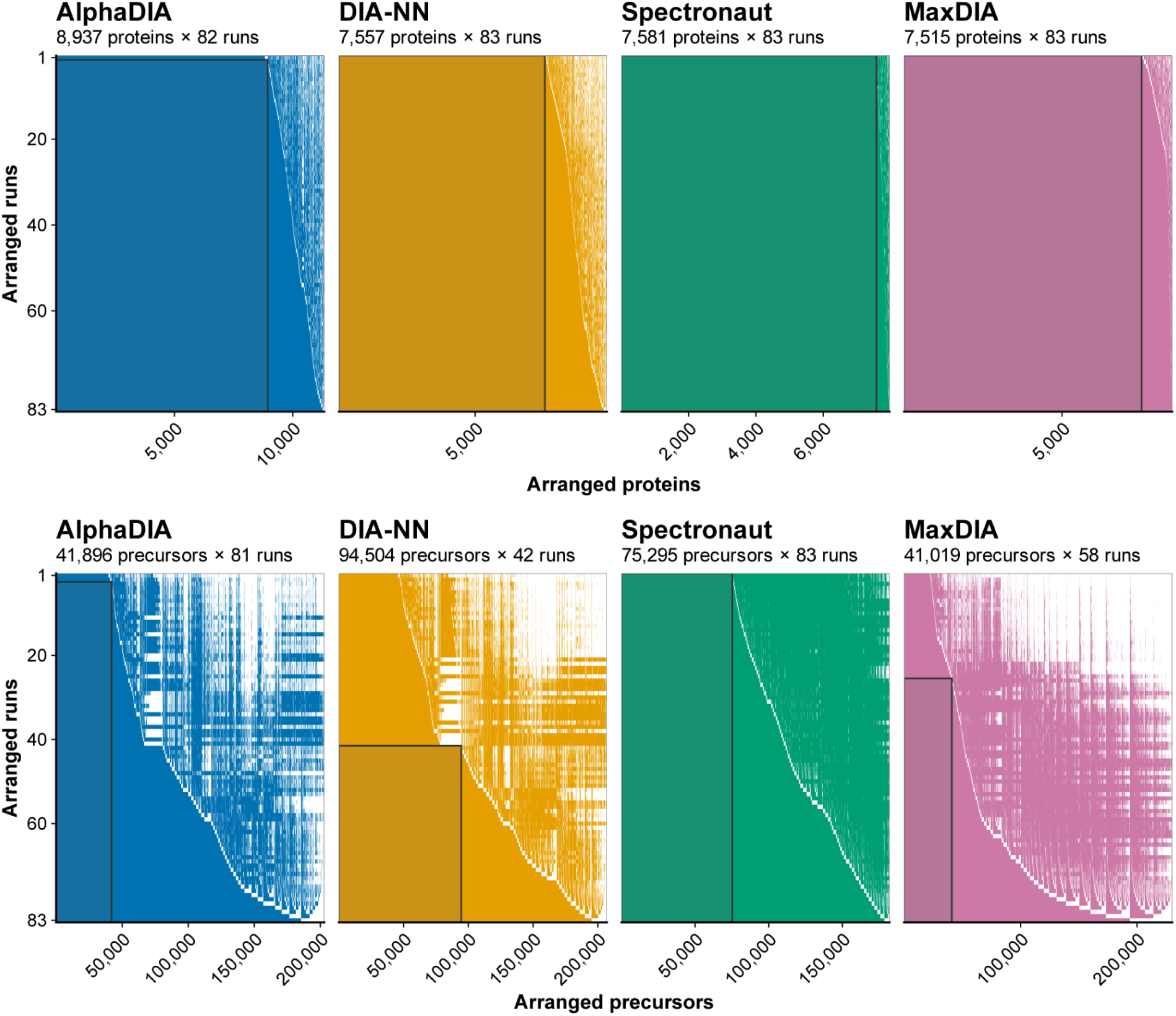
Comparison of complete protein- and precursor-level incidence submatrices across four DIA proteomics analysis pipelines. Binary detection matrices for AlphaDIA, DIA-NN, MaxDIA, and Spectronaut are shown at the protein level (top row) and precursor level (bottom row) across 83 experimental runs. Rows and columns of the original incidence matrices were rearranged using the NIMAA framework to reveal patterns of detection completeness. Colored regions indicate observed identifications, whereas white regions represent missing identifications; colors distinguish the four analysis pipelines. Shaded rectangles outlined in dark gray indicate the largest complete submatrices identified using the “rectangular element-max” heuristic, with the corresponding numbers of retained proteins or precursors and runs reported above each panel. The x-axis represents arranged proteins or precursors, and the y-axis represents arranged experimental runs. For visualization, the precursor-level incidence matrices were aggregated into consecutive display bins, with each bin classified as observed when at least 50% of its entries are present. All reported submatrix dimensions and rectangle boundaries were calculated from the original, unaggregated incidence matrices. Differences in the size and shape of the complete submatrices illustrate pipeline-dependent trade-offs between identification depth and data completeness.

More pronounced differences were observed at the precursor level. DIA-NN yielded a complete submatrix containing 94,504 precursors across 42 runs, compared with 75,295 precursors across all 83 runs for Spectronaut, 41,896 precursors across 81 runs for AlphaDIA, and 41,019 precursors across 58 runs for MaxDIA (**Figure 3**). Although DIA-NN retained the greatest number of precursors in its selected complete submatrix, this was accompanied by the exclusion of approximately half of the runs. In contrast, Spectronaut retained a large precursor set without excluding any runs. These findings demonstrate that the number of retained features and the number of retained samples must be considered jointly when evaluating complete quantitative matrices. Inspection of the arranged presence–absence matrices provided further insight into the distribution of missing values. At the protein-group level, all four pipelines contained substantial regions of complete observations, although their dimensions differed. Spectronaut exhibited a particularly large sample-complete region, comprising 7,581 protein groups across all 83 runs, with missing entries concentrated among features outside this region. At the precursor level, its sample-complete core contained 75,295 precursors, while the remaining features displayed an ordered pattern of increasingly incomplete observations. Thus, the existence of a large complete quantitative core did not imply that missing values were absent from the remainder of the matrix.

We next examined the proportion of observed entries in the quantitative matrices used for missingness analysis (**Figure 4A-B**). At the precursor level, Spectronaut showed the highest complete-submatrix retention fraction (41.4%), followed by DIA-NN (23.1%), AlphaDIA (20.1%), and MaxDIA (12.5%) (**Figure 4A**). At the protein-group level, substantially larger fractions of the original matrices were retained within complete submatrices, reaching 95.1%, 88.6%, 77.9%, and 76.8% for Spectronaut, MaxDIA, AlphaDIA, and DIA-NN, respectively (**Figure 4B**). These results indicate that protein-level aggregation enabled a greater proportion of the original quantitative matrices to be retained in fully observed submatrices across all four pipelines, reflecting improved quantitative completeness at the protein-group level.

**Figure 4.**
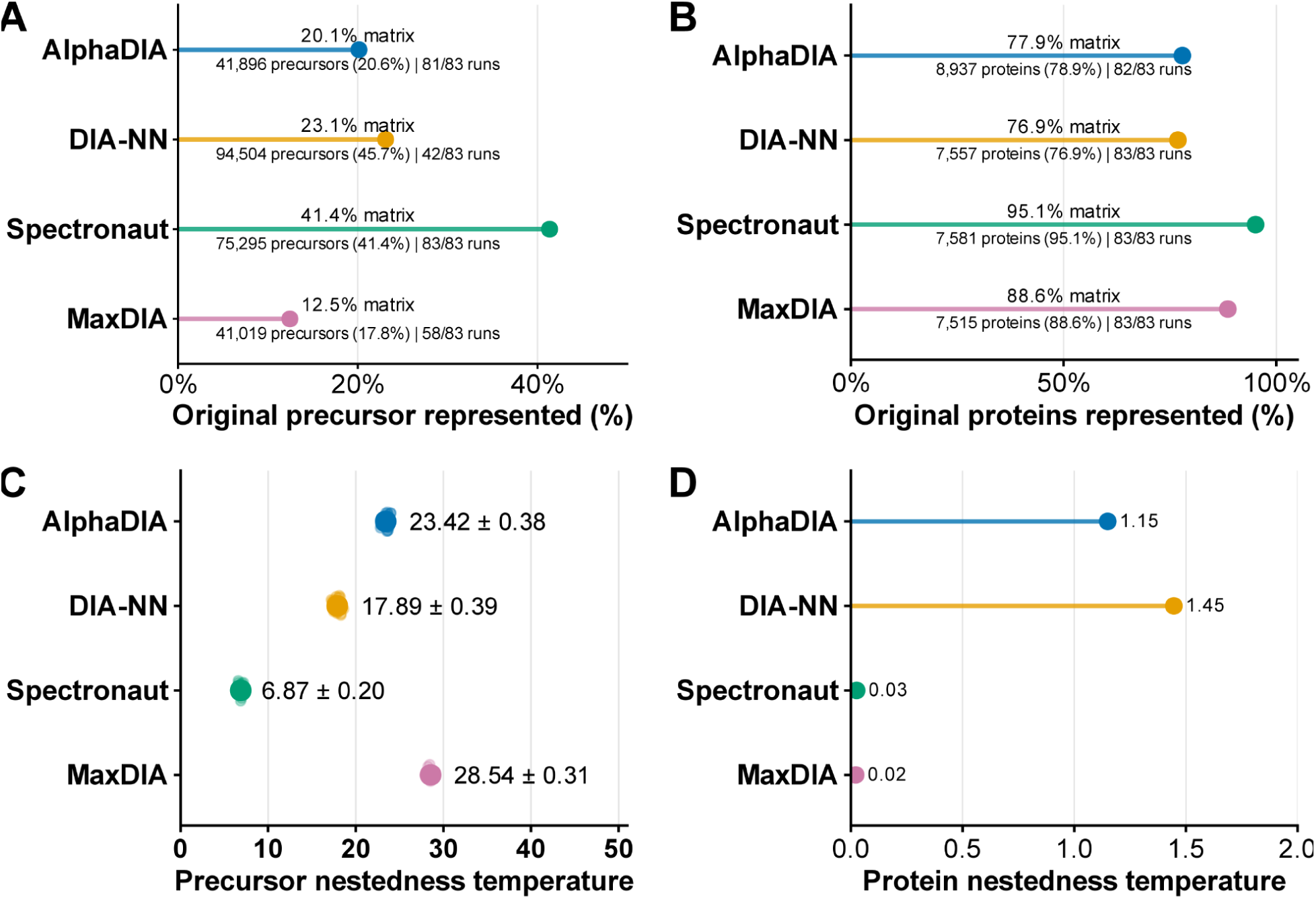
NIMAA-based assessment of quantitative matrix completeness and nestedness across four DIA proteomics analysis pipelines. (**A**) Precursor-level retention of the original quantitative matrix within the largest complete (missing-value-free) submatrix identified by NIMAA. Labels indicate the percentage of the original matrix retained, the number of precursors and their proportion of the original precursor set, and the number of runs retained out of 83. (**B**) Protein-level retention within the largest complete submatrix. Labels indicate the percentage of the original protein matrix retained, the number of proteins, and the number of runs retained out of 83. (**C**) Precursor-level nestedness temperature, calculated across 20 repeated NIMAA evaluations per pipeline. Points represent individual evaluations, with annotations showing the mean ± standard deviation. (**D**) Protein-level nestedness temperature, calculated once per pipeline, with values indicated beside each point. Lower nestedness temperatures indicate more strongly nested missingness patterns. Colors consistently identify AlphaDIA (blue), DIA-NN (orange), Spectronaut (green), and MaxDIA (pink). All analyses were performed on the same 83-sample dataset.

Although complete-submatrix retention fractions quantify the proportion of each original matrix represented by a fully observed submatrix, they do not fully characterize the organization of missing entries across the entire matrix. We therefore evaluated nestedness temperature, which measures departures from an ordered presence–absence pattern. Lower temperatures indicate stronger nestedness, potentially reflecting reproducible detection of abundant signals and progressive loss of lower-abundance features near detection thresholds. However, nestedness is also influenced by matrix completeness and software-specific processing and does not independently establish acquisition quality. At the precursor level, Spectronaut exhibited the lowest mean nestedness temperature (6.87 ± 0.2), followed by DIA-NN (18.89 ± 0.39), AlphaDIA (23.42 ± 0.38), and MaxDIA (28.54 ± 0.31), based on 20 repeated evaluations (**Figure 4C–D**). At the protein group level, temperatures were markedly lower for all pipelines, reaching approximately 0.02 for MaxDIA, 0.03 for Spectronaut, 1.15 for AlphaDIA, and 1.45 for DIA-NN. These lower protein-level temperatures are consistent with more strongly nested missingness patterns following protein-level aggregation, although this difference may partly reflect the higher overall completeness of the aggregated protein matrices.

These results demonstrate that DIA analysis pipelines differ in both the amount and the structure of missing quantitative information. Spectronaut produced the highest observed-entry fractions and the most strongly nested precursor-level missingness pattern, whereas AlphaDIA retained the greatest number of protein groups in its selected nearly sample-complete submatrix. Importantly, these metrics capture distinct properties: overall completeness describes the fraction of available observations, complete-submatrix dimensions describe the trade-off between feature and sample retention, and nestedness temperature characterizes the organization of missing entries. However, the high apparent completeness of Spectronaut warrants further consideration because the availability of numerical intensity values does not necessarily establish their quantitative reliability. In particular, software-dependent differences in the treatment and reporting of low-intensity measurements may influence the observed completeness of quantitative matrices. We therefore examined abundance-dependent residual variation and precursor- and protein-level intensity distributions to assess whether differences in data availability were accompanied by differences in quantitative precision (**Figure 5**).

**Figure 5.**
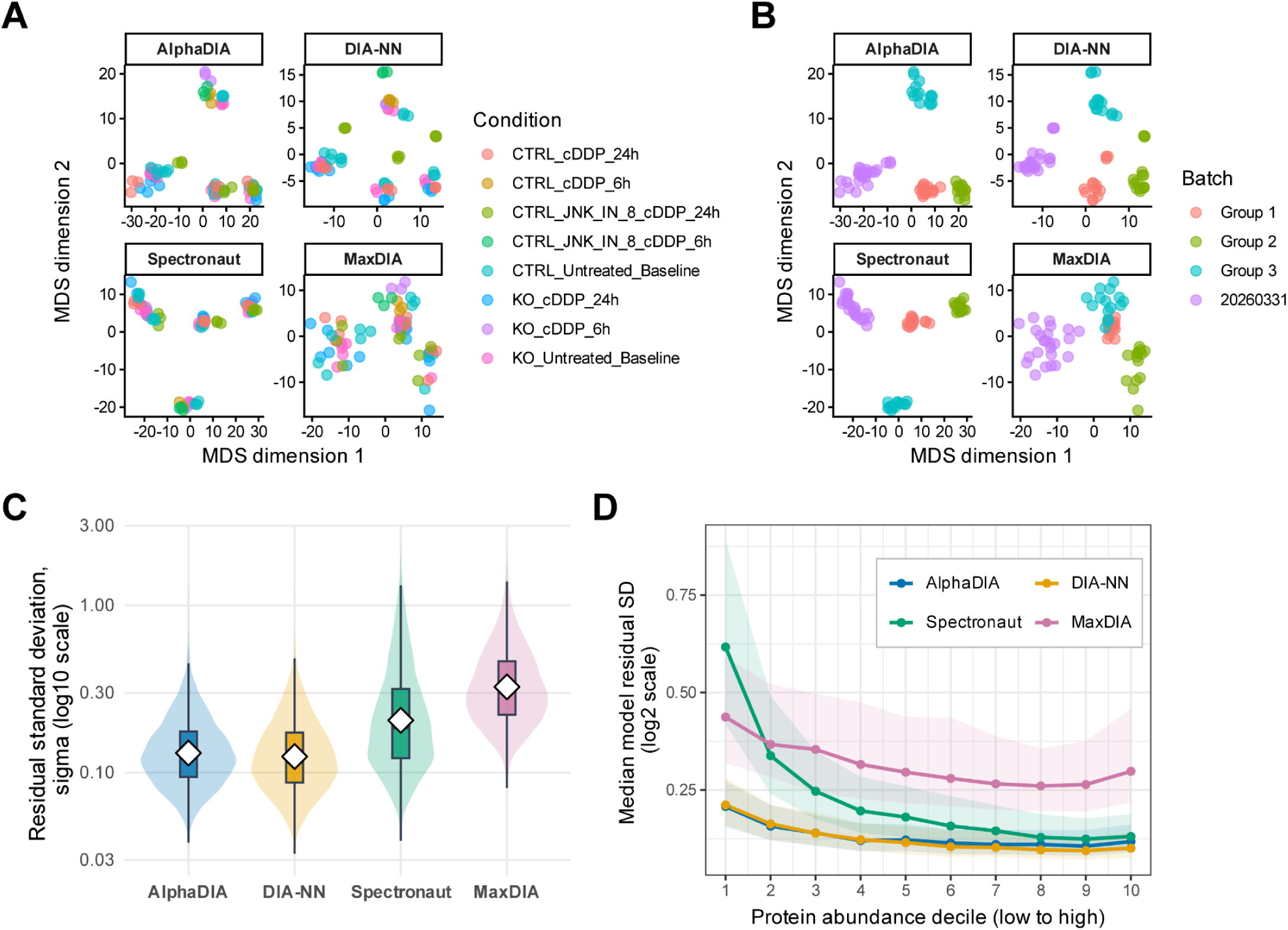
Comparison of sample-level relationships, quantitative precision, and intensity distributions across four DIA proteomics analysis pipelines. (**A**) Multidimensional scaling (MDS) plots showing the distribution of 68 samples processed with AlphaDIA, DIA-NN, MaxDIA, and Spectronaut, colored by experimental condition. (**B**) MDS plots of the same samples colored by acquisition batch, illustrating batch-associated clustering patterns across pipelines. (**C**) Distribution of protein-level residual standard deviations (σ) across pipelines, displayed on a logarithmic (log10) scale. Violin plots represent the distribution of residual variability, with embedded boxplots showing the median and interquartile range. Lower residual standard deviations indicate greater quantitative precision. (**D**) Median protein-level residual standard deviation across ten protein abundance deciles, calculated from log2-transformed protein abundances. Deciles are ordered from lowest (1) to highest (10) protein abundance. Lower values indicate greater quantitative precision.

### 3.3. Greater quantitative completeness does not necessarily correspond to higher measurement precision

To evaluate quantitative performance beyond identification coverage and missing-value completeness, we examined sample-level relationships, residual variation, and intensity distributions across the four DIA analysis pipelines. The dataset comprised five experimental preparation and acquisition batches, which were initially included in the identification and missingness analyses. Before assessing quantitative precision and downstream biological responses, we evaluated the consistency of genotype-associated proteomic patterns across batches. One batch, designated Batch 4, exhibited a substantially weaker or discordant separation between control and c-Jun knockout samples compared with the remaining batches. Sample-to-reference similarity analyses and leave-one-batch-out comparisons further supported this inconsistency (**Supplementary Figure S3**). Because the intended genotype-associated response was not consistently reproduced in this batch, its 15 LC-MS runs were excluded from subsequent quantitative and biological analyses, leaving 68 runs. This exclusion was applied uniformly across all four pipelines and was based on biological response consistency rather than technical LC-MS data quality.

Multidimensional scaling (MDS) analyses of the retained runs revealed distinct sample clustering patterns across pipelines (**Figure 5A–B**). When samples were colored by experimental condition, varying degrees of separation were observed, although substantial overlap remained between biological conditions. Coloring the same samples by acquisition batch revealed pronounced batch-associated clustering, particularly for AlphaDIA, DIA-NN, and Spectronaut. MaxDIA exhibited less clearly separated batch clusters. These findings indicate that preparation- and acquisition-associated variation remained an important feature of the dataset after batch 4 exclusion. Because treatment duration was not fully crossed with the experimental batch, the observed clustering cannot be attributed exclusively to technical variation.

Quantitative precision was evaluated using protein-level residual standard deviations (**Figure 5C–D**). AlphaDIA and DIA-NN generally exhibited the lowest residual variability, followed by Spectronaut, whereas MaxDIA showed the highest median residual standard deviation and a broader distribution. Residual standard deviations decreased with increasing protein abundance across all four pipelines, indicating lower quantitative precision for low-abundance proteins.

Spectronaut exhibited particularly elevated variability in the lowest abundance decile, whereas MaxDIA maintained comparatively high residual variability across most abundance levels.

Together, these analyses demonstrate that the four DIA pipelines differed in quantitative precision and intensity reporting even after exclusion of the batch exhibiting inconsistent genotype-associated patterns. Notably, greater quantitative completeness did not necessarily correspond to lower measurement variability. Although Spectronaut produced comparatively complete quantitative matrices, its low-abundance measurements exhibited elevated residual variation, while AlphaDIA and DIA-NN generally showed lower variability despite reporting less complete precursor-level matrices. These findings emphasize the importance of evaluating quantitative precision independently of identification yield and numerical data availability.

### 3.4. Software-dependent quantitative differences propagate into differential abundance detection

To investigate how software-dependent quantitative differences influenced downstream statistical inference, protein-level differential abundance analyses were performed using the 68-run subset. Eleven predefined biological contrasts were evaluated using a common downstream statistical framework, with models adjusted for acquisition batch (**Figure 6**). The contrasts covered genotype differences, cisplatin responses, JNK-IN-8-associated treatment effects, and comparisons between treatment durations (**Figure 6A**; **Supplementary Table S1**). Significance was defined using a Benjamini–Hochberg (BH)-adjusted *P* value below 0.05.

**Figure 6.**
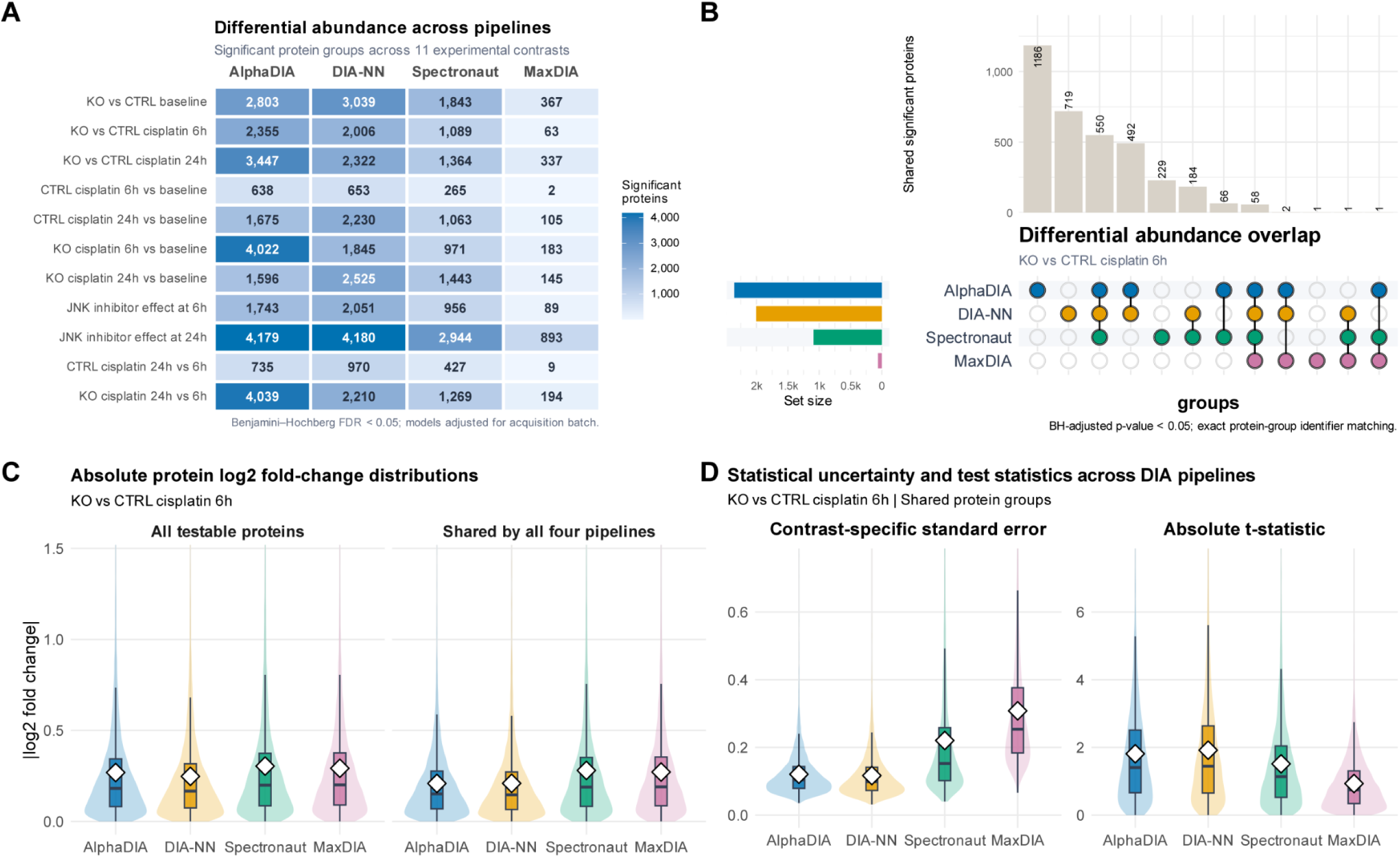
Differential protein abundance, cross-pipeline agreement, and statistical precision across four DIA proteomics analysis pipelines. (**A**) Heatmap showing the number of significantly differentially abundant protein groups identified by AlphaDIA, DIA-NN, MaxDIA, and Spectronaut across 11 experimental contrasts. Cell values indicate the number of significant protein groups, with darker blue representing higher counts. Significance was defined using the Benjamini–Hochberg-adjusted p-value (FDR < 0.05), with statistical models adjusted for acquisition batch. (**B**) UpSet plot showing the overlap of significantly differentially abundant protein groups for the knockout (KO) versus control (CTRL) comparison following 6 h of cisplatin treatment. Protein groups were matched across pipelines using exact protein-group identifiers. Vertical bars represent exclusive intersections, horizontal bars indicate the total number of significant protein groups per pipeline, and connected filled dots identify contributing pipelines. (**C**) Distributions of absolute protein log2 fold changes for the same KO versus CTRL cisplatin 6 h contrast, shown separately for all testable proteins and protein groups shared by all four pipelines. (**D**) Distributions of contrast-specific standard errors and absolute t-statistics for the same contrast, restricted to shared protein groups with finite log2 fold changes, positive finite standard errors, and finite t-statistics across all four pipelines. In panels C and D, violin plots show the distributions, with embedded boxplots indicating the median and interquartile range.

The number of significantly differentially abundant protein groups varied substantially among pipelines and biological comparisons. For the contrast between c-Jun knockout and control cells following 6 h of cisplatin treatment, AlphaDIA identified 2,355 significant protein groups, followed by DIA-NN with 2,006, Spectronaut with 1,089, and MaxDIA with 63 (**Figure 6A**). In the corresponding 24 h comparison, AlphaDIA again reported the largest significant set (3,447 protein groups), followed by DIA-NN (2,322), Spectronaut (1,364), and MaxDIA (337). However, the relative performance of AlphaDIA and DIA-NN varied across the remaining contrasts.

Differences were also evident in treatment-associated comparisons. In control cells, cisplatin exposure for 6 h resulted in 653 significant protein groups with DIA-NN, 638 with AlphaDIA, 265 with Spectronaut, and 2 with MaxDIA. The JNK-IN-8-associated comparison at 24 h yielded 4,180 significant protein groups with DIA-NN, 4,179 with AlphaDIA, 2,944 with Spectronaut, and 893 with MaxDIA. Across the 11 contrasts, AlphaDIA and DIA-NN frequently produced the largest significant sets, whereas MaxDIA consistently reported fewer significant protein groups.

To examine the agreement between pipelines, we compared significant protein-group sets for the representative 6 h genotype contrast (**Figure 6B**). The UpSet analysis revealed both overlapping and pipeline-specific significant protein groups, demonstrating that the differences in discovery counts were accompanied by differences in the identities of proteins reaching statistical significance. MaxDIA contributed a substantially smaller significant set than the other pipelines, while AlphaDIA, DIA-NN, and Spectronaut identified additional significant protein groups.

Differences in statistical detection can reflect both the availability of proteins for testing and the quantitative properties of their abundance estimates. We therefore examined the distributions of absolute log2 fold changes among testable protein groups and compared standard errors and absolute *t*-statistics for shared proteins (**Figure 6C–D**). The distributions differed among pipelines, including when comparisons were restricted to common protein groups. MaxDIA generally exhibited larger standard errors and smaller absolute *t*-statistics, consistent with its lower number of significant findings. These results indicate that differences in statistical detection were not attributable solely to differences in the number of reported protein groups; the estimated effects and their associated uncertainty also varied across software outputs. The number of statistically significant proteins is not, however, an independent measure of quantitative accuracy. Without a known reference set of true abundance changes, differences in discovery counts cannot be interpreted directly as differences in sensitivity or false-discovery control. Instead, the observed variation demonstrates that software-dependent quantitative characteristics can influence downstream statistical conclusions, even when identical raw data and a common analysis framework are used.

### 3.5. Shared protein identifications do not guarantee agreement in estimated abundance changes

To assess quantitative agreement across DIA pipelines, pairwise comparisons of protein log2 fold changes were performed using the 68-run subset for the c-Jun knockout-versus-control contrast following 6 h of cisplatin treatment . This analysis focused on protein groups with available effect estimates in the corresponding pipeline pairs. Quantitative agreement was evaluated using Lin’s concordance correlation coefficient (CCC) and the mean absolute difference in log2 fold-change estimates (MAE), providing complementary measures of concordance and effect-size discrepancies (**Figure 7**).

**Figure 7.**
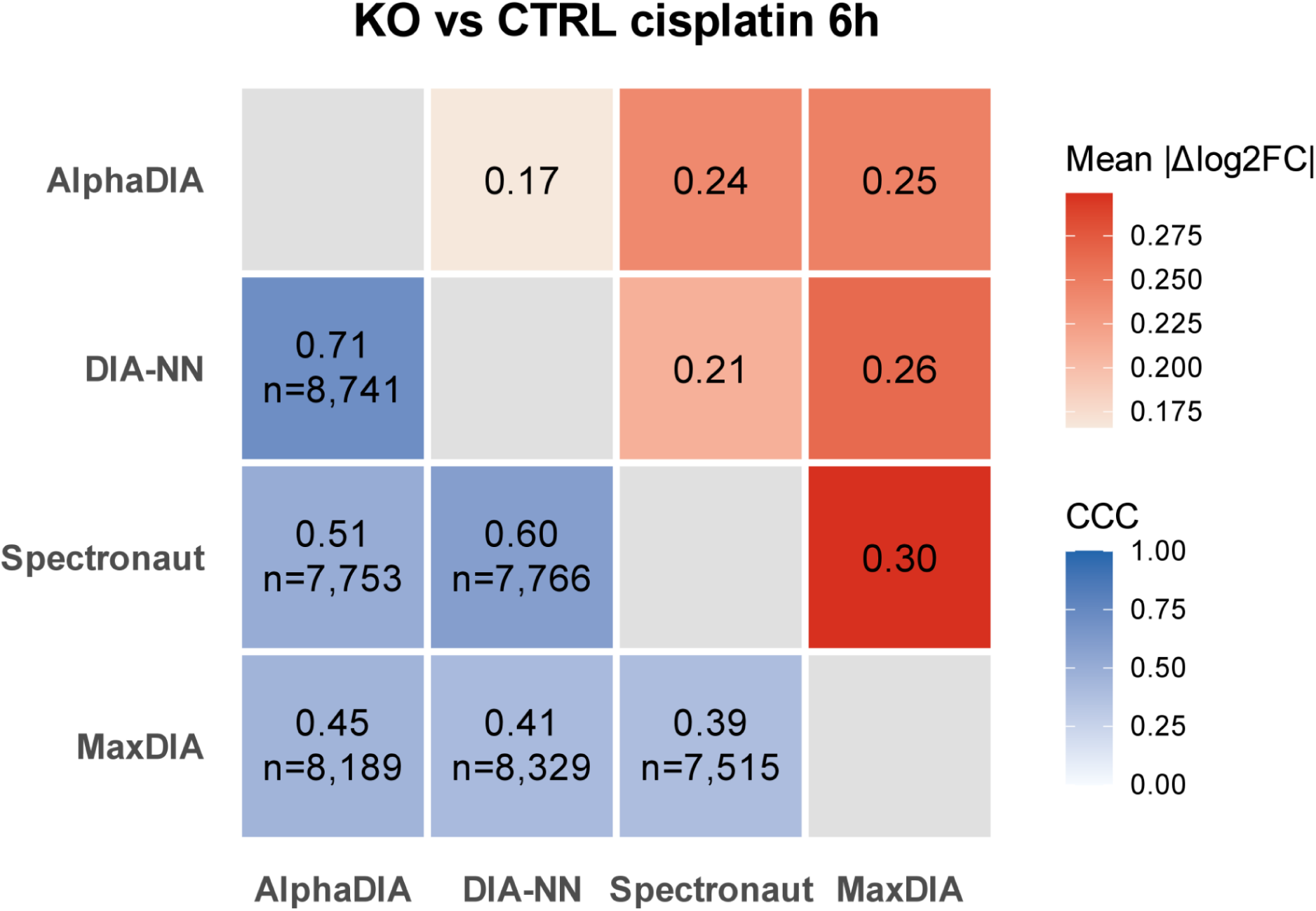
Cross-pipeline concordance and absolute differences in protein log2 fold-change estimates. Pairwise agreement in protein-level log2 fold-change (log2FC) estimates across AlphaDIA, DIA-NN, Spectronaut, and MaxDIA was evaluated for the c-Jun knockout (KO) versus control (CTRL) comparison following 6 h of cisplatin treatment, using the 68-run dataset. Analyses were restricted to protein groups with valid log2FC estimates in both pipelines of each comparison. The results are presented as a symmetric pairwise comparison matrix, with the upper triangle (red) displaying the mean absolute difference between paired log2FC estimates (MAE) and the lower triangle (blue) displaying Lin’s concordance correlation coefficient (CCC). Higher MAE values indicate greater quantitative disagreement, whereas higher CCC values indicate stronger concordance in estimated effect sizes. The number of matched protein groups (n) is indicated below the CCC value in each lower-triangular cell. Diagonal cells represent self-comparisons and are shown in gray.

Substantial differences in quantitative agreement were observed across the six pipeline combinations. AlphaDIA and DIA-NN exhibited the highest concordance (CCC = 0.71) and the smallest mean absolute difference (MAE = 0.17), indicating the greatest consistency in estimated abundance changes among the evaluated pairs. DIA-NN and Spectronaut showed the next highest concordance (CCC = 0.60; MAE = 0.21), followed by AlphaDIA and Spectronaut (CCC = 0.51; MAE = 0.24). In contrast, comparisons involving MaxDIA generally exhibited lower concordance and larger absolute differences, with CCC values ranging from 0.39 to 0.45 and MAE values from 0.25 to 0.30. The lowest agreement was observed between Spectronaut and MaxDIA (CCC = 0.39; MAE = 0.30). These differences were observed despite the comparisons being restricted to matched protein groups, demonstrating that shared protein identification does not necessarily result in equivalent quantitative effect estimates.

Pairwise scatterplots further illustrated these differences (**Supplementary Figure S5**). Although the estimated log2 fold changes showed broadly positive associations across all pipelines, considerable dispersion around the identity line was observed, indicating discrepancies in the magnitude of estimated abundance changes. This indicates that the four pipelines recovered a shared component of the biological response despite differences in their quantitative outputs. Nevertheless, considerable variation was observed around the identity line, demonstrating that agreement in the direction of an abundance change did not necessarily translate into agreement in its magnitude. Comparisons involving MaxDIA exhibited particularly noticeable deviations from the identity line, suggesting differences in estimated effect magnitudes relative to the other pipelines. These observations are consistent with the differences in CCC and MAE and highlight the distinction between qualitative agreement in the direction of biological responses and quantitative agreement in their estimated magnitudes.

These findings distinguish qualitative agreement in biological responses from quantitative agreement in effect-size estimation. Two pipelines may recover similar directional patterns while producing different fold changes, standard errors, and significance classifications. Consequently, the identification of the same protein across pipelines does not guarantee equivalent quantitative information. Together with the residual-variation analysis, these results demonstrate that the quality of DIA-derived quantitative measurements should be evaluated through both precision and cross-pipeline agreement. Identification overlap and missing-value completeness provide important information about data availability, but neither is sufficient to establish the consistency of estimated abundance changes.

### 3.6. Differences in quantitative measurements influence genotype-by-treatment interaction analyses

Finally, genotype-by-treatment interaction analyses were conducted using the 68-run subset to evaluate the consistency of complex statistical inference across the four DIA pipelines (**Figure 8**). The analysis was restricted to 7,460 protein groups testable across all four pipelines, of which only 17 were significant for the joint interaction in every pipeline. These analyses evaluated whether the response to cisplatin differed between c-Jun knockout and control cells, providing a further assessment of how quantitative differences propagate into downstream inference. Of these 7,460 protein groups, 5,492 (73.6%) were not significant in any pipeline, 1,339 (18.0%) were significant in one pipeline, 412 (5.5%) in two pipelines, 200 (2.9%) in three pipelines, and 17 (0.2%) in all four pipelines (Figure 8A). Thus, the majority of shared testable protein groups did not show a significant interaction in any pipeline, and only a relatively small subset exhibited consistent statistical significance across all four.

**Figure 8.**
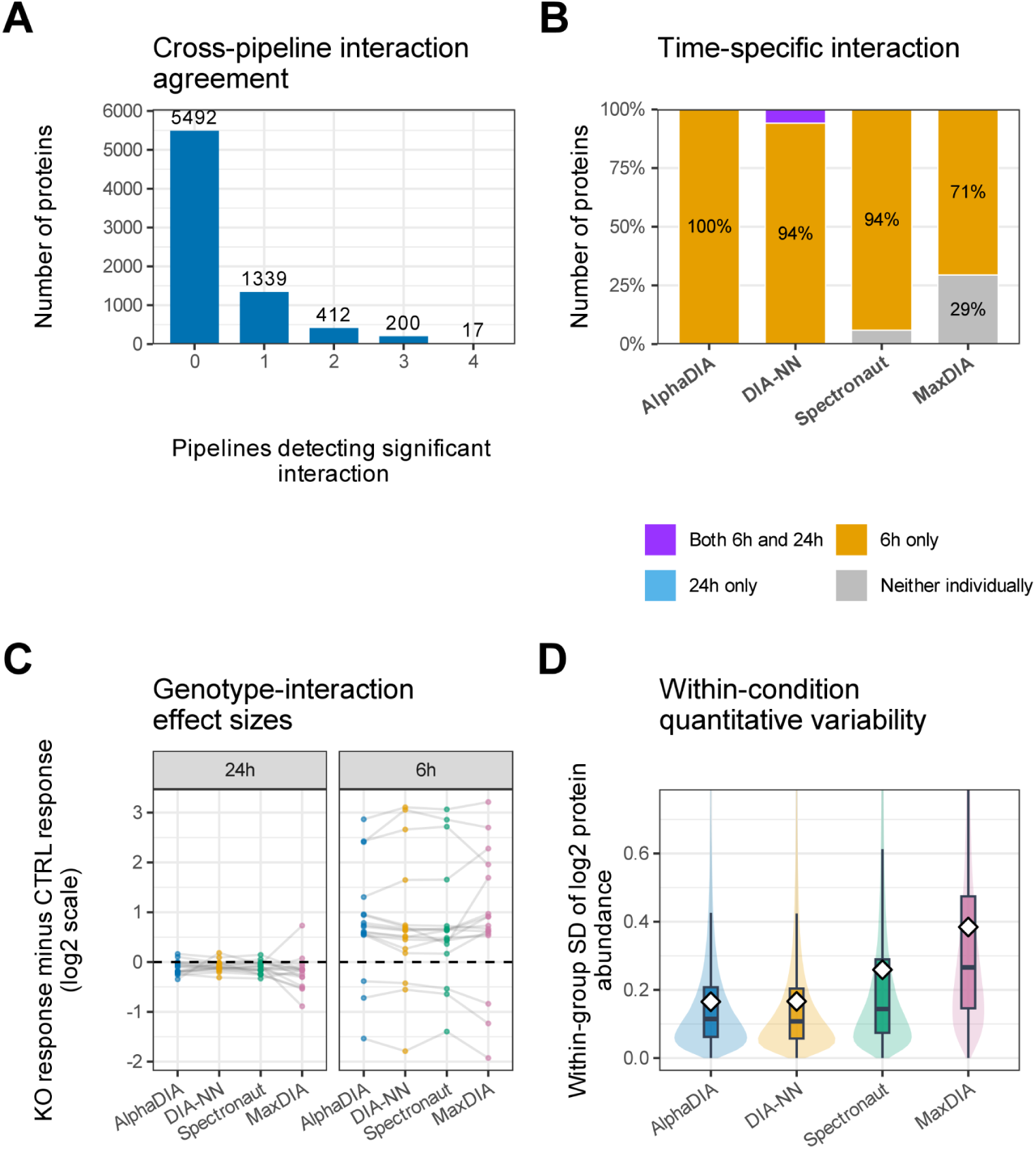
Cross-pipeline agreement, temporal genotype-dependent cisplatin responses, and within-condition quantitative variability across four DIA proteomics analysis pipelines. (**A**) Distribution of protein groups according to the number of pipelines detecting a significant genotype-by-treatment interaction, restricted to 7,460 proteins tested by all four pipelines. Significance was defined using Benjamini–Hochberg-adjusted p-values < 0.05. (**B**) Temporal classification of the 17 protein groups with significant joint interaction tests in all four pipelines, based on individual interaction tests at 6 and 24 h. (**C**) Genotype-dependent cisplatin response effect sizes for these 17 protein groups at 24 h and 6 h, expressed as KO minus CTRL responses on the log2 scale. Gray lines connect corresponding protein groups across pipelines, and the dashed horizontal line indicates zero interaction effect. (**D**) Within-condition quantitative variability, measured as the standard deviation of log2 protein abundance among LC-MS measurements within the same experimental condition and acquisition batch. Boxplots show the median and interquartile range.

To investigate the temporal characteristics of the consensus interaction set, the 17 protein groups significant in all four pipelines were further examined using time-specific interaction tests (**Figure 8B**). Most were classified as significant at 6 h but not at 24 h, although the classifications were not identical across pipelines. In MaxDIA, some proteins identified by the joint interaction test were not individually significant at either treatment duration. This distinction is consistent with the different hypotheses addressed by joint and time-specific tests: a significant joint test does not require each component test to reach significance independently.

The estimated interaction effects provided further context for these differences (**Figure 8C**). Among the consensus proteins, the 24 h interaction estimates were generally concentrated closer to zero, whereas the 6 h estimates showed greater dispersion in both positive and negative directions. These distributions were consistent with the greater frequency of 6 h-specific significance classifications. The allocation of treatment durations to different sample sets should be considered when interpreting these temporal comparisons. Because the 6 h and 24 h treatment conditions were not measured across identical preparation and acquisition batches, differences between their estimated effects cannot be interpreted independently of the experimental structure. Accordingly, the interaction analyses are used here primarily to evaluate cross-pipeline consistency in statistical inference rather than to establish the biological timing of c-Jun-dependent cisplatin responses.

Overall, the interaction analyses demonstrate that software-dependent differences persist when the same biological hypotheses are evaluated using more complex statistical models. Although 17 protein groups showed consistent evidence of a genotype-by-treatment interaction across all four pipelines, the larger differences in significance classification and effect estimates highlight the influence of quantitative data processing on downstream inference.

### 3.7. JUN abundance provides a targeted assessment of genotype-associated quantitative performance

To complement the proteome-wide benchmarking analyses, we examined the quantification of JUN, the protein encoded by the targeted c-Jun gene, across the four DIA pipelines using the retained 68-run dataset (**Figure 9**). This analysis evaluated whether the pipelines consistently captured the expected reduction in JUN abundance in knockout samples and how differences in quantification influenced effect estimates, statistical significance, and genotype discrimination.

**Figure 9.**
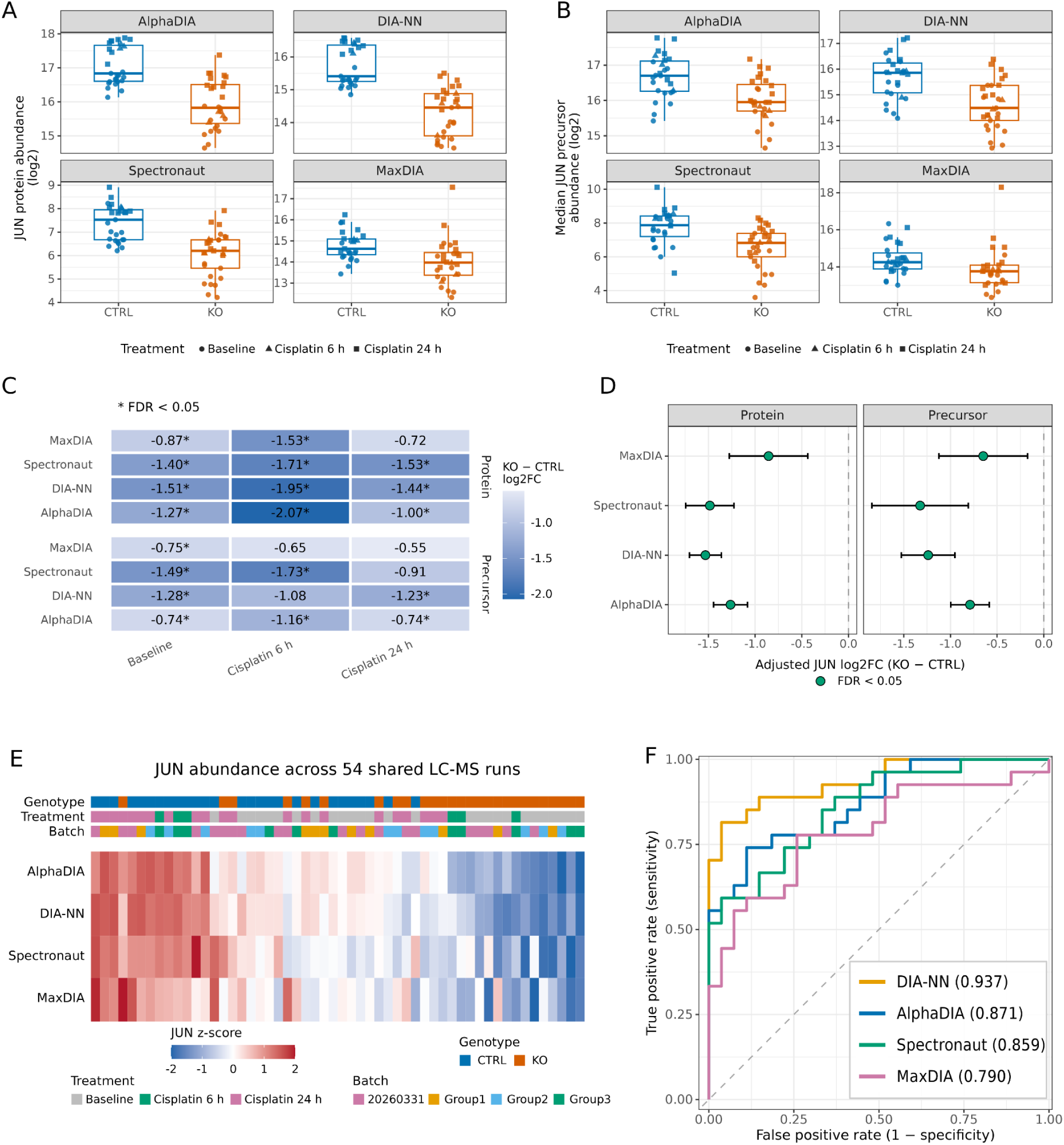
Cross-pipeline assessment of JUN abundance changes and genotype discrimination in the 68-run DIA proteomics dataset. (**A–B**) Distributions of normalized log2 JUN abundance at the protein (**A**) and precursor (**B**) levels across AlphaDIA, DIA-NN, MaxDIA, and Spectronaut. Samples are grouped by genotype (CTRL or c-Jun KO), with point shapes indicating untreated baseline, 6 h cisplatin, or 24 h cisplatin treatment. Each point represents one LC-MS run. Precursor-level abundance is defined as the median normalized log2 intensity of quantified JUN precursors within each run. Boxplots indicate the median and interquartile range, with whiskers extending to 1.5 times the interquartile range. (**C**) Treatment-specific JUN log2 fold changes (KO − CTRL) at the protein and precursor levels, estimated using linear models adjusted for experimental batch where applicable. Tile colors represent the magnitude of the genotype effect, and numerical labels indicate the estimated log2 fold changes. Asterisks denote BH-adjusted FDR below 0.05 across 24 comparisons. (**D**) Overall JUN genotype effects estimated separately for each pipeline and quantification level using linear models including genotype, treatment, and batch. Points indicate adjusted KO − CTRL log2 fold changes, and horizontal error bars represent 95% confidence intervals. Green points indicate FDR < 0.05 after BH correction across eight comparisons. (**E**) Heatmap of JUN protein abundance across 54 LC-MS runs with valid measurements shared by all four DIA pipelines. JUN abundances were independently standardized within each pipeline using z-scores, with red and blue indicating higher and lower relative abundance, respectively. Each column represents the same run across all four pipelines, and columns are ordered by decreasing mean JUN z-score across pipelines. Annotation tracks indicate genotype, cisplatin treatment, and acquisition batch. The heatmap illustrates genotype-associated differences in JUN abundance and the consistency of relative abundance patterns across DIA pipelines. (**F**) Receiver operating characteristic (ROC) curves evaluating the ability of JUN protein abundance to discriminate c-Jun KO from CTRL runs. ROC analysis was restricted to 54 runs with finite JUN protein measurements shared across all four pipelines, with lower JUN abundance used as the predictor of KO status. Legend values indicate the area under the ROC curve (AUC), ordered from highest to lowest. JNK inhibitor-treated runs were excluded from all analyses, leaving 56 eligible runs for abundance and clustering analyses, subject to pipeline-specific missing measurements. ROC comparisons were restricted to the common set of 54 quantified runs.

At both the protein and precursor levels, JUN abundance was generally lower in c-Jun knockout samples than in controls across all four pipelines (**Figure 9A–B**). However, the reported intensity scales and distributions differed substantially between pipelines. These differences were also reflected in the estimated genotype effects. At the protein level, all four pipelines reported negative knockout-versus-control log2 fold changes under baseline, 6 h cisplatin, and 24 h cisplatin conditions, although not every comparison reached statistical significance (**Figure 9C**). DIA-NN estimated effects of −1.51, −1.95, and −1.44, respectively, all significant after multiple-testing correction. AlphaDIA estimated corresponding effects of −1.27, −2.07, and −1.00, while Spectronaut reported −1.40, −1.71, and −1.53; all six comparisons were also significant. MaxDIA reported smaller or less consistently significant effects of −0.87, −1.53, and −0.72, with the 24 h comparison not reaching the significance threshold.

At the precursor level, the estimated JUN reductions were generally smaller and showed less consistent statistical significance (**Figure 9C**). In particular, the 24 h precursor-level comparison was significant for AlphaDIA and DIA-NN but not for Spectronaut or MaxDIA. Across the combined analysis, adjusted genotype-effect estimates remained negative for both protein- and precursor-level quantification in every pipeline, although their magnitudes and uncertainty differed (**Figure 9D**). Sample-level JUN abundance patterns further illustrated differences in quantitative representation (**Figure 9E**). The standardized heatmaps showed genotype-associated variation across pipelines but also revealed differences in the relative intensity patterns among individual samples. These observations indicate that the pipelines captured a broadly consistent JUN reduction while producing nonidentical sample-level quantitative profiles.

Finally, receiver operating characteristic (ROC) analysis was used to evaluate the ability of JUN protein abundance to distinguish c-Jun knockout from control samples (**Figure 9F**). To assess whether differences in peptide proteotypicity contributed to the observed discrimination performance, all retained JUN peptide sequences were independently mapped against the common FASTA database. All six distinct peptide sequences were confirmed to be JUN-specific (**Supplementary Figure S6A–B**). Furthermore, restricting MaxLFQ aggregation to the three peptide sequences common to all four pipelines preserved DIA-NN’s highest AUC (0.914; **Supplementary Figure S6C**). These findings suggest that differences in peptide proteotypicity and peptide sequence selection alone do not explain DIA-NN’s higher genotype discrimination. DIA-NN achieved the highest area under the curve (AUC = 0.937), followed by AlphaDIA (0.871), Spectronaut (0.859), and MaxDIA (0.790). The consistently higher observed discrimination achieved by DIA-NN across both peptide selection strategies indicates that its JUN abundance measurements more effectively distinguished the intended biological groups within this dataset. This finding is particularly relevant because JUN represents the direct target of the genetic perturbation and therefore provides a biologically meaningful endpoint for assessing quantitative performance. Although all four pipelines detected reduced JUN abundance in knockout samples, DIA-NN combined the strongest genotype discrimination with relatively low quantitative variability and consistent detection of significant JUN depletion across treatment conditions. These results provide a study-specific basis for prioritizing DIA-NN over the other evaluated pipelines when reliable quantification of the c-Jun knockout-associated response is the primary analytical objective. While the broader benchmark did not identify a universally superior pipeline across all performance criteria, the JUN analysis demonstrates how a predefined biological endpoint can guide software selection when conventional identification and completeness metrics yield different rankings.

## 4. Discussion

This study compared four DIA proteomics analysis pipelines—AlphaDIA, DIA-NN, MaxDIA, and Spectronaut—using identical LC-MS raw data and a harmonized downstream evaluation framework. The benchmark focused on identification coverage, the amount and structure of missing quantitative values, and the reliability of quantitative measurements and downstream statistical inference. Eighty-three technically accepted runs were used to assess identification and missingness characteristics, while a subset of 68 runs was used for quantitative precision and biological statistical analyses. The findings demonstrate that these dimensions of performance are related but not interchangeable.

Substantial differences were observed in identification yield and quantitative completeness. MaxDIA reported the largest initial precursor feature set and the highest median number of precursors per protein group but exhibited the lowest precursor-level completeness. In contrast, Spectronaut reported fewer precursor features while producing the highest observed-entry fractions and a large sample-complete precursor submatrix. Complete-submatrix and nestedness analyses further demonstrated that the usability of quantitative data depends not only on the proportion of missing entries but also on their organization across features and samples. These observations emphasize that a greater number of reported identifications does not necessarily translate into more complete quantitative information.

Greater apparent completeness also did not necessarily correspond to higher quantitative precision. In the 68-run analysis, AlphaDIA and DIA-NN generally exhibited lower protein-level residual variation, whereas Spectronaut showed elevated variability among low-abundance proteins and MaxDIA exhibited comparatively high variability across abundance levels. Spectronaut additionally displayed a distinct low-intensity precursor population that persisted after filtering and normalization, with differences in intensity distributions remaining evident after MaxLFQ protein aggregation. Although the origin of this pattern remains unresolved, these findings highlight the importance of distinguishing numerical data availability from quantitative reliability. Because completeness and precision were evaluated using different but overlapping analysis populations, their relationship should be interpreted as a comparison of pipeline-level characteristics rather than a direct within-sample association. Differences in quantitative performance were reflected in downstream statistical inference. Across 11 biological contrasts, AlphaDIA and DIA-NN frequently identified larger sets of significantly differentially abundant protein groups, whereas MaxDIA generally reported fewer. Pairwise fold-change comparisons showed broadly consistent directions of abundance change but differences in estimated magnitudes and statistical uncertainty. Agreement was particularly limited for complex biological inference: among 7,460 protein groups testable across all four pipelines, only 16 were significant for the joint genotype-by-treatment interaction in every pipeline. These findings demonstrate that software-dependent quantitative differences can influence statistical conclusions even when the same biological comparisons are evaluated. However, larger numbers of significant proteins do not necessarily indicate greater analytical accuracy.

The targeted analysis of JUN provided a biologically relevant basis for comparing quantitative performance across pipelines. All four pipelines reported lower JUN abundance in knockout samples than in controls, consistent with the intended genetic perturbation. However, the estimated effect sizes, statistical significance, and ability to distinguish genotypes differed across pipelines. DIA-NN showed the strongest genotype discrimination based on JUN abundance, indicating greater agreement between its quantitative measurements and the known knockout and control classifications. This result was consistent with the clearer correspondence between JUN-based sample clustering and genotype labels observed for DIA-NN. Combined with its relatively low quantitative variability and consistent detection of significant JUN depletion, these findings provide converging evidence that DIA-NN most effectively captured the intended genotype-associated response among the evaluated pipelines. Consequently, DIA-NN emerged as the preferred pipeline for this study, demonstrating the value of incorporating biologically relevant endpoints alongside conventional identification and quantitative performance metrics when selecting DIA analysis software.

Several limitations should be considered when interpreting these findings. First, the benchmark was based on a single biological dataset, and relative pipeline performance may differ across experimental systems, acquisition methods, and sample characteristics. Although 83 technically accepted LC-MS runs were included in the identification and missingness analyses, 15 runs from Batch 4 were excluded from subsequent quantitative and statistical analyses because their genotype-associated proteomic response was inconsistent with the remaining batches. This exclusion was based on biological response consistency rather than demonstrated LC-MS measurement failure, and its underlying cause remains unresolved. The resulting 68-run subset also differed in sample composition and statistical power, while selection based on genotype-associated patterns may have influenced subsequent estimates of genotype discrimination. Software-specific intensity scales and reporting conventions further limit direct comparisons of absolute abundance values. The evaluated software versions also differed in recency, particularly Spectronaut 17.1, meaning that the findings may not fully represent the performance of more recent releases. Finally, the absence of an independent quantitative reference prevents direct evaluation of absolute quantitative accuracy and limits conclusions about identification correctness and statistical error rates.

Despite these limitations, analyzing the same raw DIA-MS measurements using harmonized inputs and a common downstream evaluation framework enabled a systematic comparison of software-dependent performance under biologically relevant experimental conditions. The results demonstrate that pipeline selection should reflect the primary analytical objective, whether maximizing identification coverage, minimizing missingness, improving quantitative precision, or obtaining consistent statistical evidence for biological effects. Future benchmarks incorporating reference materials with known abundance changes, independent biological validation, and datasets from different experimental systems would help establish the generalizability of these findings. As emphasized by Jafari *et al.*, confidence in biological conclusions can be strengthened by integrating complementary computational and experimental evidence rather than relying on a single validation approach^27^.

In conclusion, DIA analysis pipelines differ not only in identification yield but also in missingness structure, quantitative precision, and downstream biological inference. Higher identification counts did not necessarily translate into greater quantitative completeness, while more complete datasets did not consistently provide more precise abundance estimates. The targeted JUN analysis demonstrated that these differences can directly influence the ability to distinguish biologically defined sample groups. Although no pipeline consistently outperformed the others across all benchmarking criteria, DIA-NN provided the strongest JUN-based genotype discrimination alongside relatively low quantitative variability, supporting its selection for the biological objectives of this study. These findings highlight the importance of evaluating DIA proteomics software through complementary technical and biological performance measures rather than relying on identification counts or data completeness alone.

## Material and methods

### Cell culture, genetic perturbation, and drug treatment

HGSC cell line CAOV-3 was cultured in DMEM (Gibco) with 10% FBS (Gibco) under standard conditions at 37°C and 5% CO₂. Stable c-Jun knockout cells were generated using the CRISPR/Cas9 method. In short, cells were infected with lentiviruses carrying the lentiCRISPRv2 plasmid with target gRNA (fw: CCGGTCTACGCAAACCTCA, rev: TGAGGTTTGCGTAGACCGG) for 24 h and further selected using puromycin. As a control, a non-targeting CRISPR/Cas9 system was used. Control and c-Jun knockout cells were subjected to the designated treatment conditions. Cisplatin was administered at 3μM, and JNK-IN-8 was administered at 3μM in the combination-treatment condition. Cells were collected after 6 or 24 h of treatment. Untreated samples were included as reference conditions. Details of biological replication, treatment allocation, and sample collection are provided in Supplementary Figure S1.

### Experimental design and sample preparation

This study used a HGSC cell model to investigate proteomic responses to c-Jun perturbation and pharmacological treatment. Experimental conditions included non-targeting CRISPR control (CTRL) and c-Jun knockout (KO) cells under untreated conditions or following cisplatin exposure. An additional treatment condition combined cisplatin with the JNK inhibitor JNK-IN-8. Treated samples were collected after 6 or 24 h, enabling comparisons of genotype-associated differences, treatment responses, and treatment-duration effects. Biological samples were distributed across four primary experimental batches, with sample preparation performed independently by different teams. A fifth batch comprised independently prepared aliquots from selected biological samples. Consequently, some measurements represented separate technical preparations of shared biological material rather than independent biological replicates. The complete dataset comprised 84 LC-MS/MS runs across the five batches. Batch identifiers were retained throughout data processing and statistical analysis to account for potential preparation- and acquisition-associated variation.

### Proteomics sample preparation

Cell samples were lysed in a buffer containing 8 M urea, 100 mM ammonium bicarbonate, and 0.5% sodium deoxycholate (SDC) using zirconium oxide beads for mechanical homogenization, vortexing, and sonication. Protein concentrations were determined using a BCA assay (Thermo Fisher Scientific) with BSA dilution series as standards, and proteins were subjected to reduction with 5 mM tris(2-carboxyethyl)phosphine (TCEP) and alkylation with 20 mM iodoacetamide (IAA) for 15 min at 25 °C in the dark. Samples were subsequently diluted with 100 mM ammonium bicarbonate to reduce the urea concentration to ≤2 M, followed by overnight digestion with trypsin at 37°C. Following digestion, SDC was precipitated by acidification with trifluoroacetic acid (TFA) to a pH < 2 and centrifugation, and the resulting peptides were purified and desalted using C18 solid-phase extraction tips (Thermo Fisher Scientific). Acetonitrile (50%) containing 0.1% TFA was used to elute the peptides, which were then dried under vacuum and resuspended in 0.1% TFA. An amount of peptide digest corresponding to 500 ng of initial protein was loaded onto Evotip Pure tips (Evosep Biosystems) according to the manufacturer’s protocol. Where selected biological samples were processed more than once separate aliquots were prepared independently and retained as distinct technical measurements.

### LC-MS/MS data acquisition

LC-MS/MS analysis was performed using an Orbitrap Astral mass spectrometer (Thermo Fisher Scientific) controlled by Thermo Scientific Xcalibur software (version 4.7.102.25) and coupled to an Evosep Eno system (Evosep Biosystems). Samples were analyzed using the 60 samples-per-day (SPD) gradient method with an 8 cm × 150 μm performance analytical column (Evosep Biosystems), interfaced online with the mass spectrometer via an EASY-Spray ion source. The column oven temperature was maintained at 40°C. Mobile phases A and B consisted of 0.1% formic acid in water and 0.1% formic acid in acetonitrile, respectively. The Orbitrap Astral mass spectrometer was operated in positive ionization mode. MS1 scans were acquired at a resolution of 240,000 over an m/z range of 380–980. The RF lens was set to 40%, the MS AGC target to 500%, and the maximum injection time to 5 ms. Data-independent acquisition (DIA) MS/MS scans were acquired using a 2 Th isolation window over an m/z range of 150–2,000. The MS/MS AGC target was normalized to 500%, and the higher-energy collisional dissociation (HCD) collision energy was normalized to 25%.

### DIA data processing and software configuration

All MS raw files were analyzed using four software pipelines: AlphaDIA (version 2.1.2), DIA-NN (version 2.5.1 Academia), MaxDIA implemented in MaxQuant (version 2.7.5.0), and Spectronaut (version 17.1). Each pipeline received the same raw measurements and protein sequence database, including target and contaminant protein sequences. Equivalent search settings were specified wherever supported, including enzyme specificity and the permitted number of missed cleavages. Spectral libraries were generated internally by each pipeline using its respective algorithms rather than supplied as a common external library. Software-specific processing was performed using the settings documented in https://github.com/jafarilab/MSProt2026Paper. These included the relevant identification, false-discovery-rate control, quantification, and protein-group reporting settings. Because the software packages differ in their internal algorithms and output conventions, equivalent intended settings did not necessarily correspond to identical computational procedures. Explicit missing-value imputation was disabled wherever supported, and no missing-value imputation was performed during downstream quantitative processing. Missing entries in the exported quantitative matrices were retained as missing values. This approach allowed software-dependent differences in reported quantitative completeness and missingness structure to be evaluated without introducing additional values through downstream imputation.

### Sample quality assessment and analysis populations

Sample quality assessment was performed using precursor-intensity distributions and cross-pipeline comparisons of quantitative profiles. Of the 84 original LC-MS runs, one run (Group1_c-jun_KO_1) was excluded because its precursor-intensity distribution showed a pronounced shift and differed in shape from those of other runs across all pipelines, leaving 83 runs for identification coverage and missingness analyses. The consistency of genotype-associated proteomic responses across acquisition batches was subsequently assessed using sample-to-reference similarity and leave-one-batch-out analyses. Based on these assessments, 15 runs from Batch 4 were excluded from quantitative precision and downstream biological analyses, leaving 68 runs. This exclusion was based on the consistency of the biological response rather than evidence of technical LC-MS failure. Both analysis populations were defined consistently across all four DIA pipelines.

### Assessment of genotype-associated proteomic consistency across acquisition batches

To evaluate the consistency of genotype-associated proteomic patterns across acquisition batches, leave-one-batch-out (LOBO) classification was performed independently for each DIA analysis pipeline using normalized log2 protein-group abundances. Samples treated with JNK-IN-8 were excluded, retaining control (CTRL) and c-Jun knockout (KO) samples under untreated baseline and cisplatin-treated conditions. In each iteration, one acquisition batch was held out, and a genotype-associated protein signature was constructed using only the remaining batches. To account for treatment-associated abundance differences, protein intensities were centered using condition-specific midpoints between the training CTRL and KO mean abundances. For each protein, the standardized difference between KO and CTRL means was calculated using the training-set standard deviation. Up to 400 proteins with the largest absolute standardized differences were selected to construct a weighted genotype signature, with positive scores indicating KO-like abundance patterns. Signature scores were calculated for samples in the held-out batch without using their genotype labels. Discrimination between KO and CTRL samples was evaluated using the area under the receiver operating characteristic curve (ROC AUC), with KO defined as the positive class and the score direction fixed across all evaluations. Protein selection, normalization parameters for signature construction, and signature weights were recalculated independently for each training fold, preventing information from the held-out batch from influencing signature estimation. The resulting batch-specific AUC values were compared across the four DIA pipelines (**Supplementary Figure S3C**).

### Precursor identification and protein-group representation

Identification coverage was compared using the precursor and protein-group identifiers reported by each pipeline. For cross-pipeline precursor comparisons, precursor identities were represented by the stripped peptide sequence and charge state, thereby collapsing distinct modified forms sharing the same unmodified sequence and charge. Shared and pipeline-specific precursor sets were summarized using intersection analyses. Protein-group overlap was assessed using the reported protein-group identifiers. Because protein inference and grouping procedures differ across software packages, exact identifier agreement was interpreted as a measure of reporting concordance rather than definitive equivalence of the underlying protein identifications. The number of unique peptide sequence–charge combinations assigned to each protein group was also calculated to compare precursor-to-protein representation across pipelines.

### Precursor-level filtering

Precursor-level filtering was performed separately for each DIA analysis pipeline using its corresponding quantitative matrix. To retain features with reproducible measurements in at least one experimental condition, precursors were required to have positive, non-missing intensities in at least two-thirds of the LC-MS runs within any single condition. The minimum number of required observations was calculated separately for each condition and rounded up to the nearest integer. This condition-aware criterion allowed features associated with specific biological conditions to be retained without requiring detection across the entire dataset. Precursors were additionally required to have valid precursor identifiers, stripped peptide sequences, and protein-group annotations. Entries flagged as decoys, reverse hits, or potential contaminants were excluded when the corresponding annotations were available. Proteotypic filtering was applied according to the annotations provided by each pipeline. For DIA-NN, only precursors explicitly annotated as proteotypic were retained. For MaxDIA, a single protein identifier in the corresponding annotation was used as a proxy for proteotypic assignment. Equivalent proteotypic status could not be reliably determined from the available AlphaDIA and Spectronaut outputs; therefore, no additional proteotypic restriction was applied to those pipelines. No minimum number of peptides per protein was imposed. Following filtering, 62.5% of AlphaDIA precursors, 67.9% of DIA-NN precursors, 90.4% of Spectronaut precursors, and 63.6% of MaxDIA precursors were retained (Supplementary Figure S2). These proportions reflect both the common reproducibility criterion and differences in the annotation fields available for software-specific filtering^28^.

### Quantitative matrix completeness and missingness analysis

Quantitative completeness was assessed separately at precursor and protein-group levels using the 83-run dataset. For each pipeline, quantitative matrices were constructed with features as rows and LC-MS runs as columns. Missing values were preserved, and observed entries were distinguished from missing entries when constructing presence–absence matrices. Complete-submatrix analysis was performed using NIMAA to identify large subsets of features and runs containing no missing entries. This approach was used to characterize the trade-off between the number of retained quantitative features and the number of retained LC-MS runs. The overall proportion of observed entries was calculated for each precursor- and protein-level matrix. Missingness structure was further assessed using nestedness temperature, which quantifies departures from an ordered presence–absence pattern. Lower temperatures indicate stronger nestedness. At the precursor level, nestedness temperature was calculated using the binmatnest method implemented in the bipartite R package. For each DIA pipeline, 20 random subsets of 5,000 precursors were sampled without replacement within each iteration, retaining all 83 LC-MS runs. Repeated evaluations were performed to summarize the stability of the nestedness estimates, and results were reported as means and standard deviations.

### Quantitative normalization and measurement variability

Quantitative precision was evaluated using the 68-run analysis subset. Precursor-level intensity distributions were examined before and after the filtering and normalization procedures applied in the downstream workflow. Protein-level quantitative matrices were constructed using the corresponding pipeline outputs and the specified protein quantification approach, including MaxLFQ-based protein intensities where applicable. Sample relationships were assessed using multidimensional scaling (MDS), with samples annotated by biological condition and acquisition batch. These analyses were used to examine the relative contributions of biological and batch-associated variation to the quantitative profiles. To compare measurement variability across pipelines, protein-level abundance values were analyzed using a common statistical framework accounting for the relevant experimental factors. Residual standard deviations were calculated for individual protein groups and summarized across pipelines. Variability was also examined across protein-abundance deciles to assess whether quantitative precision differed according to signal abundance. Because the pipelines differed in intensity scales and reporting conventions, comparisons focused on within-pipeline variability and relative quantitative behavior rather than direct equivalence of absolute intensity values.

### Differential abundance analysis

Protein-level differential abundance analysis was conducted using the 68-run subset and a common downstream statistical framework. Eleven predefined contrasts were evaluated, covering genotype-associated differences, cisplatin responses, JNK-IN-8-associated treatment effects, and comparisons between treatment durations. Statistical models incorporated the relevant experimental factors and acquisition batch. For each contrast, protein-level log2 fold changes, standard errors, test statistics, and *P* values were obtained. Multiple-testing correction was performed using the BH procedure, and protein groups with adjusted *P* values below 0.05 were considered statistically significant. The number and identity of significant protein groups were compared across pipelines. Shared and pipeline-specific significant sets were examined using intersection analyses. To distinguish differences in protein availability from differences in quantitative inference, comparisons of fold changes, standard errors, and test statistics were also performed on protein groups that were testable across the relevant pipelines.

### Cross-pipeline fold-change concordance

The agreement in estimated protein abundance changes was evaluated through pairwise comparisons of log2 fold changes across the four pipelines. Protein groups shared between each pair of outputs were matched using the corresponding identifiers, and fold-change estimates were compared for representative biological contrasts. Scatterplots were used to visualize agreement, dispersion, and systematic differences in estimated effects. These analyses were interpreted as measures of cross-pipeline concordance rather than direct assessments of absolute quantitative accuracy.

### Genotype-by-treatment interactions and targeted JUN analysis

Genotype-by-treatment interactions were evaluated using the 68-run subset and a common statistical framework across all four pipelines. Protein groups testable in every pipeline were used to compare interaction effects, statistical significance, and within-condition variability. Significance was defined using BH-adjusted *P* values below 0.05. JUN protein and precursor abundances were examined as targeted measures of the intended genetic perturbation. After excluding JNK-IN-8-treated samples, 56 runs remained for genotype-associated abundance comparisons across untreated, 6 h, and 24 h conditions. Adjusted genotype effects were estimated using linear models incorporating genotype, treatment, and acquisition batch, with 95% confidence intervals and BH correction. For the JUN abundance heatmap, measurements were standardized independently within each pipeline using z-scores. The analysis was restricted to 54 LC-MS runs with finite JUN protein abundance measurements shared across all four pipelines. Runs were ordered by decreasing mean JUN z-score across pipelines, without hierarchical clustering. Genotype discrimination was assessed using ROC analysis, with lower JUN abundance indicating knockout status. ROC curves were calculated using 54 runs with finite JUN measurements shared across all pipelines, and performance was summarized by the area under the curve (AUC).

### Statistical analysis and reproducibility

All downstream analyses were conducted using R (4.6.0) and the analysis scripts available in the study’s GitHub repository (https://github.com/jafarilab/MSProt2026Paper). The same analysis definitions, significance thresholds, and sample inclusion criteria were applied across pipelines wherever supported by the exported data. Statistical significance was assessed using two-sided tests unless otherwise specified. Multiple-testing correction was performed using the BH procedure, with an adjusted *P-value* threshold of 0.05. Details of the statistical models, normalization procedures, software packages, and analysis parameters are provided in the corresponding GitHub repository.

## Author Contributions

M.J. conceived the study. M.J. and M.V. supervised and coordinated the project. P.C. and M.J. performed the computational analyses underlying the DIA pipeline comparison. U.V., P.C., F.R., S.K., N.A., and M.J. prepared the initial manuscript draft. Under the supervision of O.C., N.A. performed the cell culture, cell treatments, and gene knockout experiments. P.C., A.S., S.M., A.C., G.C., A.P., I.H., H.H.W., S.K., N.M., J.M., I.T., F.R., M.K., Y.C., and R.N. contributed to mass spectrometry sample preparation, experimental procedures, and computational analyses across four independent experimental batches. R.S. and S.T.T. contributed to the experimental design and preparation of an additional experimental batch. T.M., S.W., M.W., R.Z., S.T.T., M.V., R.S., and M.J. provided scientific expertise, methodological guidance, and advisory supervision. All authors contributed to manuscript review and revision and approved the final version.

## Acknowledgments

We gratefully acknowledge the support of the Doctoral Programme in Biomedicine (DPBM) at the University of Helsinki and sincerely thank Liisa Kauppi for her valuable guidance and support throughout the project. The proteomics analyses were carried out at the Meilahti Proteomics Unit of the Helsinki Proteomics Center. We gratefully acknowledge HiLIFE (Helsinki Institute of Life Science) and Biocenter Finland for their support of the proteomics research infrastructure.

## Data Availability

The proteomics data analysis outputs and associated software parameter files generated in this study have been deposited in the ProteomeXchange Consortium via the PRIDE repository under the dataset identifier PXD087288 (https://doi.org/10.6019/PXD087288).

## Code Availability

The R scripts and analysis reports used for data processing, benchmarking, statistical analysis, and visualization are available in the study’s GitHub repository: https://github.com/jafarilab/MSProt2026Paper.

## Supplementary files Supplementary

**Supplementary Figure S1.**
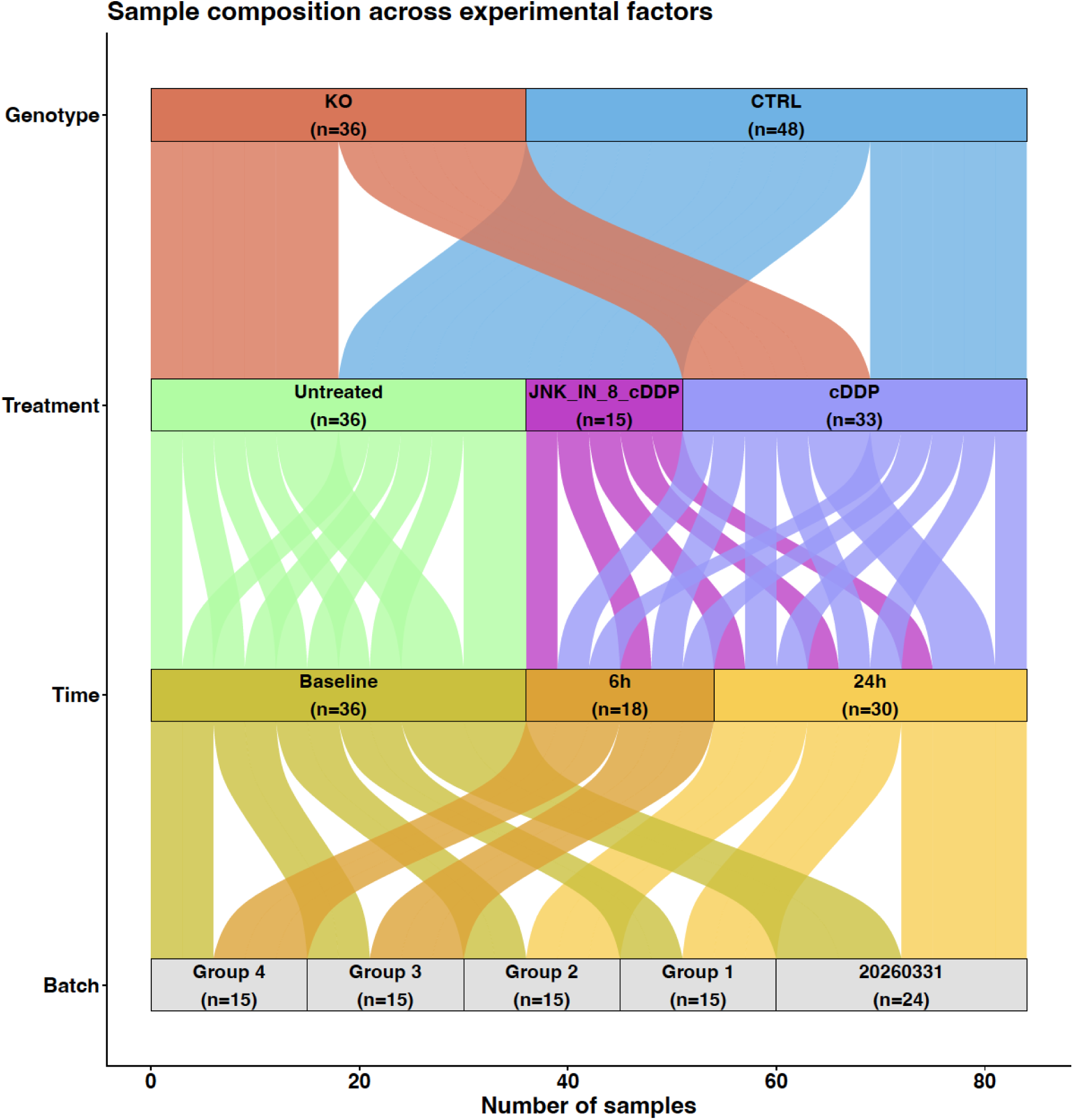
Composition of the LC-MS dataset across experimental factors. Alluvial diagram illustrating the distribution of 84 LC-MS runs across genotype, treatment, time point, and acquisition batch. The dataset comprises 48 control (CTRL) and 35 c-Jun knockout (KO) samples, including 35 untreated samples, 33 cisplatin-treated samples, and 15 samples receiving combined JNK-IN-8 and cisplatin treatment. Samples are distributed across baseline (n = 36), 6 h (n = 18), and 24 h (n = 30) experimental time points and five acquisition batches (20260331 and Groups 1–4). Colored strata indicate the categories within each experimental factor, with labels showing the corresponding sample counts. Connecting flows represent the distribution of samples across experimental conditions and acquisition batches.

**Supplementary Figure S2.**
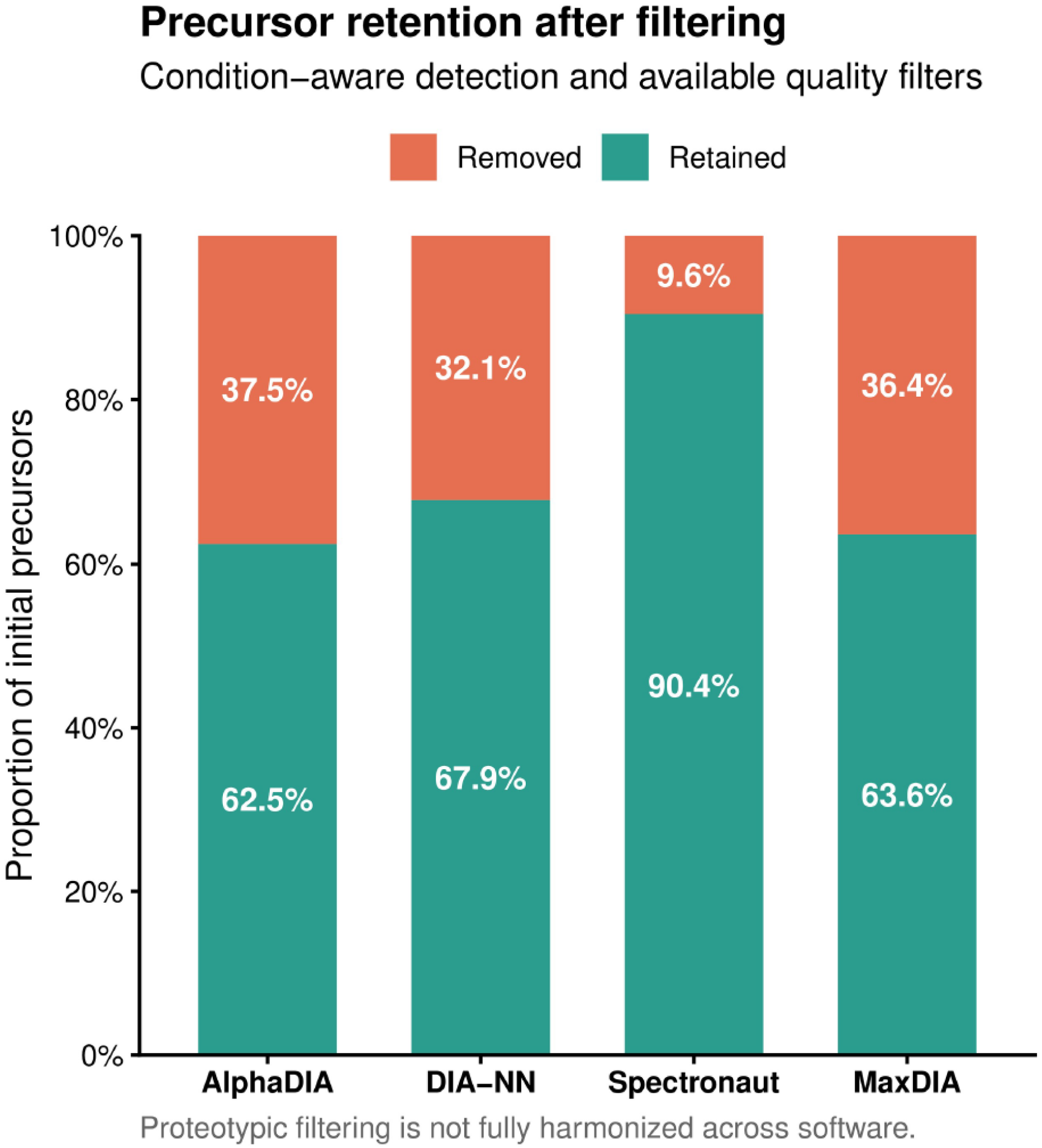
Precursor retention following filtering across four DIA analysis pipelines. Stacked bar plots showing the proportions of precursor identifiers retained or removed following condition-aware detection filtering and available identification-quality filters for AlphaDIA, DIA-NN, Spectronaut, and MaxDIA. Precursors were required to be detected in at least two-thirds of samples within at least one experimental condition, with additional filtering based on available precursor and protein annotations, decoy and contaminant flags, and proteotypic status where identifiable. Retention rates were 62.5% for AlphaDIA, 67.9% for DIA-NN, 90.4% for Spectronaut, and 63.6% for MaxDIA. Green and orange segments indicate retained and removed precursors, respectively, with percentages calculated relative to the initial precursor counts within each pipeline. Because the availability and definition of proteotypic annotations differed among pipelines, the filtering criteria were not fully harmonized across software.

**Supplementary Figure S3.**
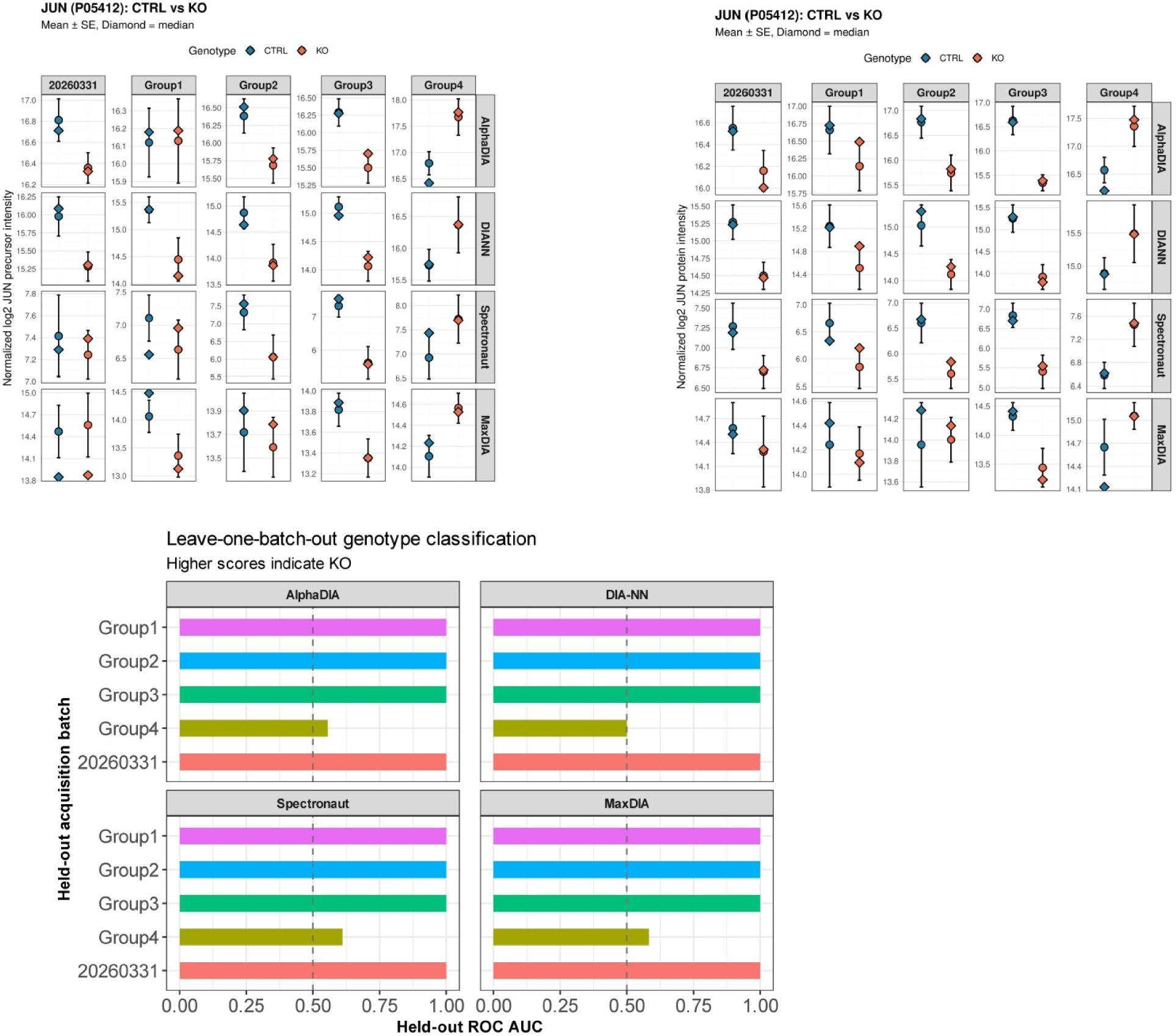
Evaluation of c-Jun-associated quantitative patterns and genotype discrimination across acquisition batches. **(A)** Comparison of normalized log2 JUN (UniProt: P05412) precursor intensities between control (CTRL) and c-Jun knockout (KO) samples across five acquisition batches and four DIA pipelines. **(B)** Corresponding comparison of JUN protein-group abundances between CTRL and KO samples. In panels A and B, blue and orange symbols represent CTRL and KO samples, respectively. Circles indicate group means, error bars represent standard errors, and diamonds indicate medians. Measurements are displayed separately by acquisition batch and DIA pipeline. **(C)** Leave-one-batch-out (LOBO) evaluation of proteome-wide genotype-associated signatures. For each held-out acquisition batch, a genotype signature was derived from the remaining batches and evaluated for its ability to distinguish CTRL and KO samples in the excluded batch. Horizontal bars indicate held-out receiver operating characteristic area under the curve (ROC AUC) for each pipeline, with the dashed vertical line marking chance-level discrimination (AUC = 0.5). Genotype discrimination was nearly perfect in batches 20260331 and Groups 1–3, whereas Group 4 exhibited substantially weaker discrimination across all four pipelines. These findings highlight inconsistent genotype-associated quantitative patterns in Group 4.

**Supplementary Figure S4.**
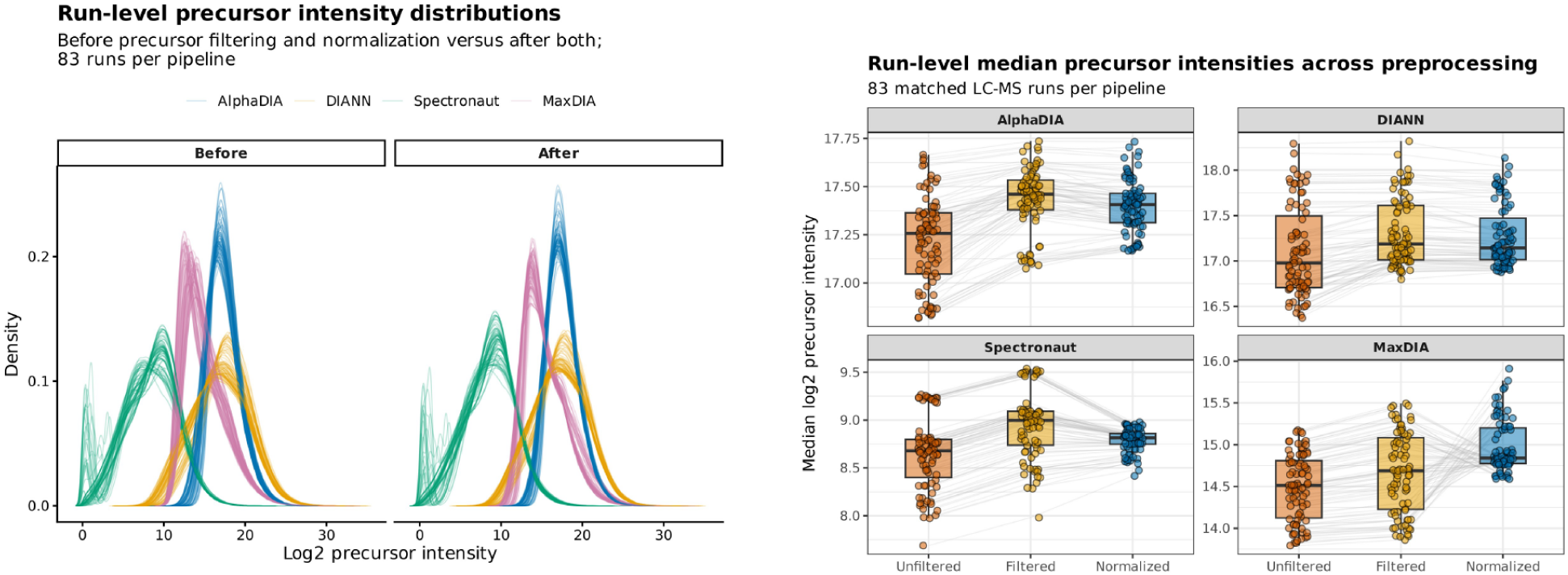
Effects of precursor filtering and normalization on run-level intensity distributions. (A) Kernel density distributions of log2 precursor intensities before precursor-level filtering and normalization (Before) and following both processing steps (After). Curves represent individual LC-MS runs, colored according to the DIA analysis pipeline. Distributions were calculated separately for each of the 83 retained runs per pipeline using all finite precursor intensities. (B) Run-level median log2 precursor intensities at three processing stages: before precursor filtering (Unfiltered), after filtering but before normalization (Filtered), and after median-of-ratios normalization (Normalized). Each point represents the median intensity of quantified precursors within an individual run, and gray lines connect measurements from the same run across processing stages. Boxplots indicate the median and interquartile range of run-level medians, with whiskers extending to 1.5 times the interquartile range. Together, these panels illustrate the effects of filtering and normalization on precursor-intensity distributions and between-run intensity alignment across the four DIA pipelines.

**Supplementary Figure S5.**
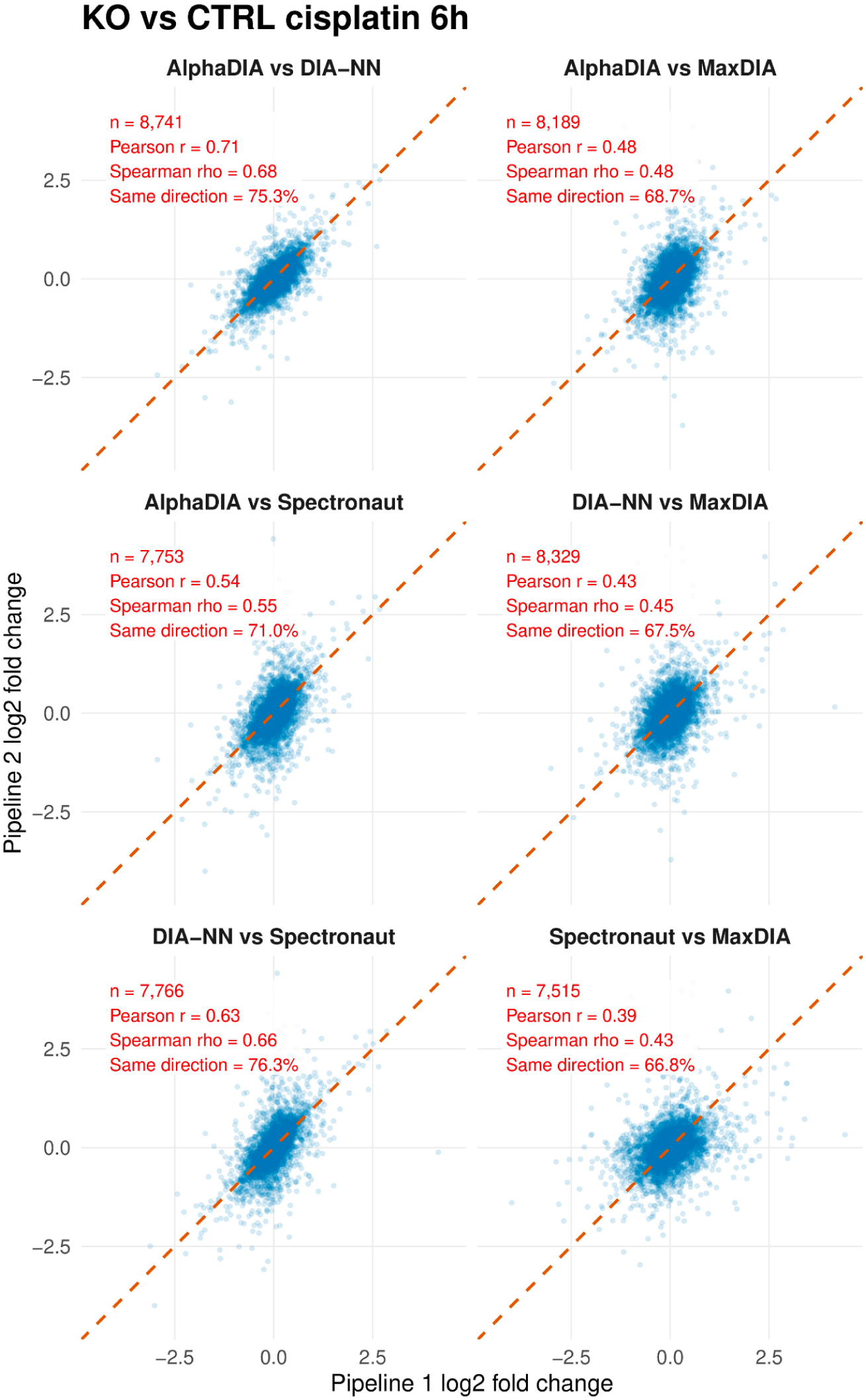
Pairwise agreement in protein-level log2 fold-change estimates across DIA analysis pipelines. Scatterplots comparing protein-level log2 fold-change estimates for c-Jun knockout versus control samples following 6 h of cisplatin treatment across AlphaDIA, DIA-NN, MaxDIA, and Spectronaut. All six pairwise pipeline combinations are presented. Each point represents a protein group with fold-change estimates available from both pipelines. The x- and y-axes indicate log2 fold-change estimates from the first and second pipelines named in each panel, respectively. Orange dashed lines represent the line of identity (y = x), indicating perfect agreement between pipelines. Panel annotations report the number of matched protein groups (n), Pearson correlation coefficient, Spearman rank correlation coefficient, and percentage of proteins showing concordant fold-change directions. These comparisons illustrate the agreement and variability in estimated protein-level differential abundance effects across pipelines, complementing the concordance correlation coefficient (CCC) and mean absolute error (MAE) summaries presented in Figure 7.

**Supplementary Figure S6.**
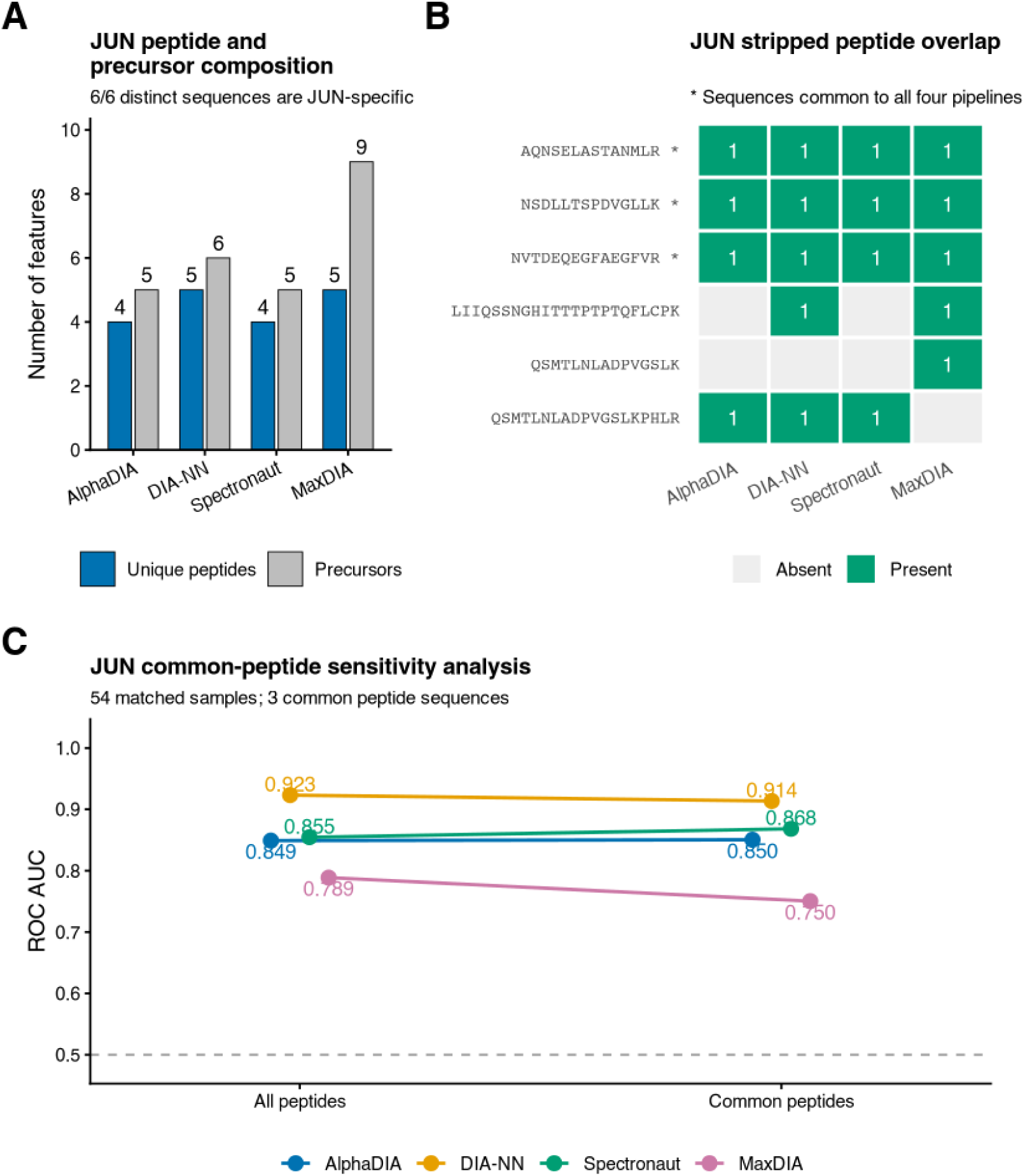
JUN peptide proteotypicity and sensitivity of genotype discrimination to peptide selection. **(A)** Number of distinct stripped JUN peptide sequences and corresponding precursors retained by each pipeline. Peptide specificity was independently verified against the common FASTA database, accounting for leucine/isoleucine indistinguishability. **(B)** Presence–absence matrix of JUN-specific peptide sequences across pipelines. Asterisks indicate sequences common to all four pipelines. **(C)** ROC AUC comparison following MaxLFQ aggregation of all retained JUN precursors or those corresponding to the three common peptide sequences. Analysis was performed using 54 matched samples, excluding JNK inhibitor-treated samples. The dashed line indicates random discrimination (AUC = 0.5).

